# Autoimmune disruption of IFN-γ immunity can underlie tuberculosis

**DOI:** 10.64898/2026.11.30.770374

**Authors:** Jessica N. Peel, Hailun Li, Joseph Vellutini, Rui Yang, Elsa Feredj, Masato Ogishi, Chu-Fu Yeh, Ji Eun Han, Candice Lainé, Camille Soudee, Jing-Ya Ding, Chiachi Lo, Adrian Gervais, Paul Bastard, Tom Le Voyer, Jérémie Rosain, Anish Behere, Clément Conil, Yoann Seeleuthner, Ahmad Yatim, Danyel Lee, Meredith Ramba, Michelle Adler, Daniel W. Fitzgerald, Andrés A. Arias, Christophe Delacourt, Etablissement du Sang study group, Andrés Baena, Manuela Tejada Giraldo, Luis Fernando Barrera, Klaus Reither, Damien Portevin, Sebastien Gagneux, Jerry Hella, Hellen Hiza, Mohamed Sasamalo, Hanaa Skhoun, Ahmed Abid, Hanane El Ouazzani, Ismail Abderrhamani Ghorfi, Hicham Souhi, Federico Martinón-Torres, Alberto Gómez-Carballa, Antonio Salas, GEN-COVID Study Group, Luis Ignacio Gonzalez Granado, Alberto Gomez-Carballa, Antonio Salas, Nahal Mansouri, Ismael Reisli, Antonio E. Figueiredo, Paula Correia, Ayca Kiykim, Yildiz Camcioglu, Sefika E. Bozdemir, Romain Levy, Yildiran Alisan, Sara Sebnem Kilic, Anne Bourgarit, Frederic Mechai, Aziz Bousfiha, Jamila El Baghdadi, Seyed Alireza Mahdaviani, Jacques Fellay, Stuart G. Tangye, Gregory C. Ippolito, Jason Lavinder, Davood Mansouri, Dusan Bogunovic, Peng Zhang, Laurent Abel, Aurelie Cobat, Jacinta Bustamante, Anne Puel, Nils Landegren, Stéphanie Boisson-Dupuis, Cheng-Lung Ku, Jean-Laurent Casanova

## Abstract

Autoantibodies (auto-Abs) neutralizing IFN-γ have been detected in rare individuals, typically adults of Asian descent carrying HLA-DRB1*15:02 and/or 16:02 alleles, who develop infections with weakly virulent nontuberculous mycobacteria (NTM). Here using an antigen-agnostic approach, we report auto-Abs neutralizing IFN-γ or antagonizing the IFN-γR2 chain of its receptor in 31 otherwise healthy individuals with tuberculosis (TB). These auto-Abs identify individuals at markedly increased odds of TB [OR = 86.32, P=9.24E-13] and disproportionately affect female children and adolescents of diverse ancestries, distinguishing this condition from the prevailing profile of those with neutralizing auto-Abs underlying infections with NTM. Otherwise preserved cellular IFN-γ-mediated immunity in these patients suggest that the auto-Abs are the primary determinant impairing antimycobacterial defense. Individuals with IFN-γR2 auto-Abs display global B cell disruptions without significant HLA associations. Conversely, individuals with IFN-γ auto-Abs often carry HLA-DRB1*15:02 and/or *16:02, in which case they display a global auto-Ab repertoire suggestive of disrupted T cell tolerance, exhibit heightened neutralizing potency, and are prone to severe extrapulmonary TB. Thus, autoimmune disruption of IFN-γ immunity can underlie TB and is found in ∼5% of children and adolescents with TB.

**One Sentence Summary:** Auto-Abs to IFN-γ or IFN-γR2 predispose to TB, revealing autoimmune disruption of IFN-γ immunity in host defense.

**Graphical Abstract:** 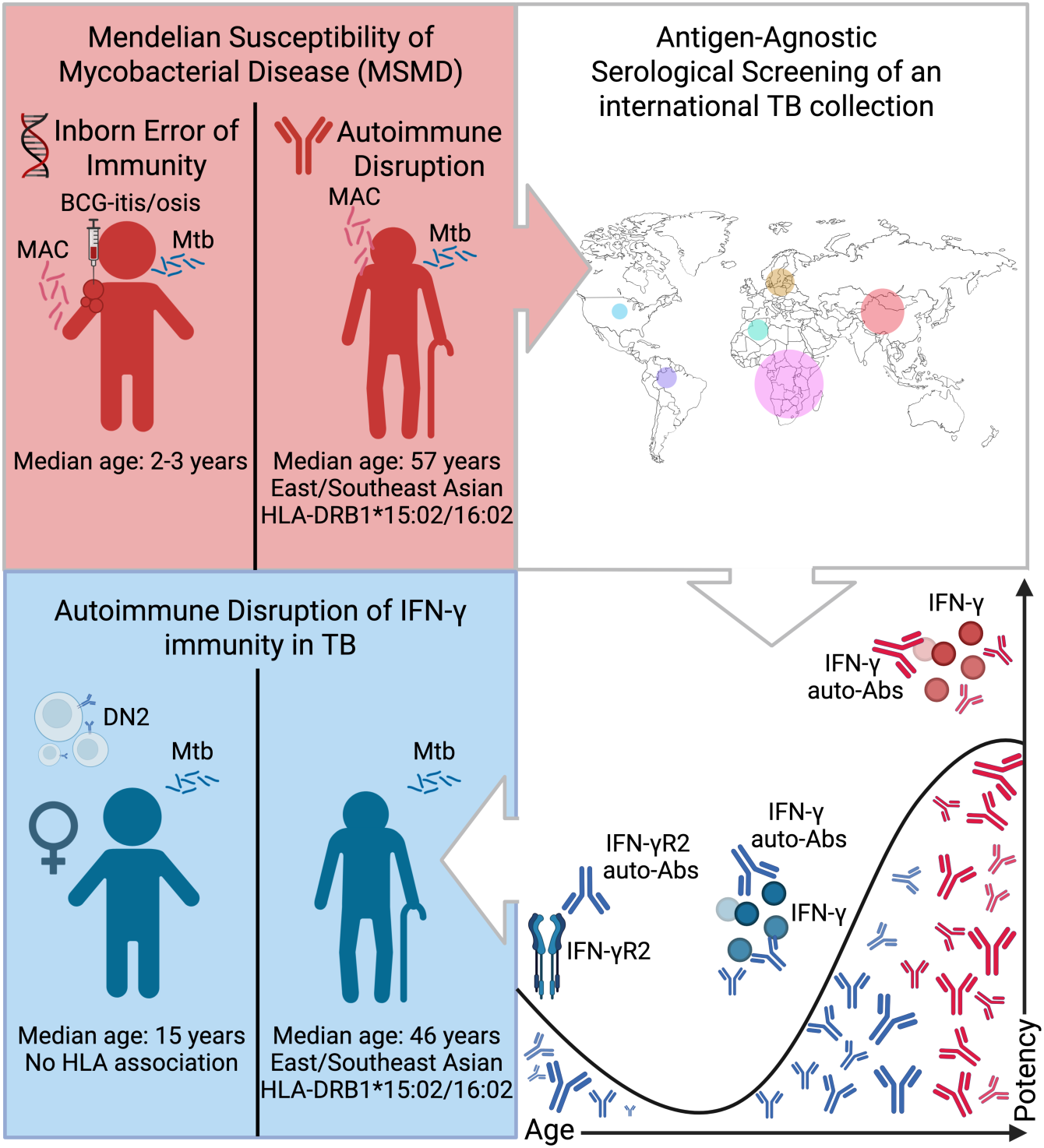

## Introduction

Monogenic inborn errors of immunity (IEI) can underlie rare or common life-threatening infectious diseases in otherwise healthy individuals(*1–5*). Mendelian susceptibility to mycobacterial disease (MSMD) is a rare, often early-onset inherited predisposition to clinical disease caused by weakly virulent mycobacteria, such as *Mycobacterium bovis* Bacille Calmette-Guérin (BCG) vaccines and nontuberculous mycobacteria (NTM) (*6–8*). Patients are also susceptible to a common mycobacterial disease, tuberculosis (TB), which is caused by the 1,000-fold more virulent *Mycobacterium tuberculosis* (Mtb), as well as other intra-macrophagic microorganisms (*9*). MSMD is typically ‘isolated’ but can be ‘syndromic’ when associated with the occurrence of at least one other phenotype, infectious or otherwise. MSMD, whether ‘isolated’ or ‘syndromic,’ displays genetic heterogeneity with causal mutations in 22 genes, yet shares physiological homogeneity, as all known causes - except possibly ZNFX1 deficiency (*10*) - severely impair interferon gamma (IFN-γ)-dependent immunity (*6–8, 11*). Mutations disrupt IFN-γ production (*IFNG, IL12B, IL12RB1, IL12RB2, IL23R, TYK2, ISG15, RORC, TBX21, MCTS1*), IFN-γ responses (*IFNGR1, IFNGR2, STAT1, JAK1, CYBB, USP18*), or both (*IRF1, IRF8, NEMO, SPPL2A*), while *CCR2* deficiency impairs monocyte recruitment to sites of infection (*12*). Patients with isolated TB and no familial history of MSMD may carry rare *IL12RB1* or *TYK2* genotypes that impair IL-12/IL-23–induced IFN-γ immunity due to incomplete penetrance of MSMD (*13–17*). Overall, the penetrance and severity of mycobacterial disease is inversely correlated with IFN-γ activity, demonstrating that IFN-γ-dependent immunity is a quantitative determinant of antimycobacterial defense (*18*).

Potently neutralizing anti-IFN-γ autoantibodies (auto-Abs) can underlie a rare, acquired, adult-onset IFN-γ deficiency, marked by a selective vulnerability to NTM and other intra-macrophagic microorganisms including TB, thereby providing an autoimmune phenocopy of MSMD (*19–23*). Acquired autoimmune IFN-γ deficiency is typically considered ‘syndromic’ as many of the previously healthy adults often present with disease-associated co-morbidities (*24, 25*). In contrast to patients with inborn errors of IFN-γ immunity, of the >600 reported cases of neutralizing IFN-γ auto-Abs since 2004, most patients were adults and originated from East or Southeast Asia (*21, 24, 26*). Remarkably, neutralizing IFN-γ auto-Abs were found to be almost exclusively associated with two HLA class II haplotypes that are more common in populations originating from these regions than elsewhere: HLA-DRB1*16:02/DQB1*05:02 and HLA-DRB1*15:02/DQB1*05:01(*27–30*). Although these alleles are almost exclusively associated with neutralizing IFN-γ auto-Abs, they are insufficient to drive their development (*31*). Presently, there are no other known genetic determinants of the neutralizing IFN-γ auto-Abs, and no disease-causing IFN-γ auto-Abs have ever been described in patients with TB as their sole clinical phenotype.

An estimated 25% of the global population has evidence of prior Mtb infection, yet only 5–10% of these individuals develop TB (*32–34*). Despite being one of history’s deadliest infectious diseases, TB remains endemic in many countries. In 2024, an estimated 10.6 million new individuals developed TB and 1.4 million died - its highest incidence since global monitoring began in 1995 and surpassing COVID-19 as the world’s leading infectious disease killer (*35–37*). Inborn errors of IFN-γ immunity account for fewer than 0.1% of TB cases overall, while the common P1104A variant of *TYK2* alone is estimated to underlie about 1% of TB cases in individuals of European descent (*38, 39*). Although it remains unclear whether acquired autoimmune IFN-γ deficiency can underlie TB, more than 20 years have passed since the first documented autoimmune phenocopy of MSMD -where the patient had TB prior to their infections with NTM - suggesting that preexisting IFN-γ auto-Abs may have contributed to their TB (*20*). Additionally, naturally occurring non-neutralizing auto-Abs against IFN-γ are common in the general population and antagonistic anti-IFN-γR2 auto-Abs have been identified in individuals with Down syndrome, though their clinical relevance in mycobacterial disease remains unclear (*31, 40*). As TB remains largely unexplained, we hypothesized that auto-Abs disrupting IFN-γ immunity may underlie a proportion of TB cases, albeit at lower titers and/or lower affinities than those driving NTM, capable of neutralizing only low but physiological concentrations of IFN-γ and thus evading detection to date. In this context, we systematically screened individuals with unexplained TB for auto-Abs that would impair IFN-γ immunity.

## Results

### International cohorts of patients with TB

We studied 1,654 TB patients, 335 known contacts or infected controls, and 1,488 general population individuals, with an equal sex distribution across all groups (SFig. 1A, Supplementary Table 1). We also included 177 patients with severe COVID-19 pneumonia and 89 patients with multisystem inflammatory syndrome in children (MIS-C) to serve as infectious controls (SFig. 1A). In this patient cohort, 322 (19.5%) had extrapulmonary TB (EPTB) and 1,332 (80.5%) had pulmonary TB (PTB) which is in concordance with the general distribution of EPTB and PTB (SFig. 1B). Patients diagnosed with TB between 2009 and 2023 were enrolled based on clinical signs and evidence of Mtb infection—including imaging (X-ray/CT), histology (granulomas, acid-fast bacilli), culture-confirmed Mtb from respiratory or tissue samples, and, in some cases, immunological testing—while excluding individuals with known genetic etiologies of mycobacterial disease. The median age of patients with EPTB was 14 years, with ages ranging from 1 to 94 years, showing an overrepresentation of individuals under 20 years (SFig. 1C-D, Supplementary Table 1), consistent with the known age distributions of people with EPTB (SFig. 1C-D, Supplementary Table 1). The median age of patients with PTB was 35 years, with ages ranging from 1 to 91 years, showing an overall overrepresentation of adults (SFig. 1C-D, Supplementary Table 1). Since TB poses a global health burden and neutralizing IFN-γ auto-Abs have not been previously detected in TB patients, we included ethnically diverse individuals, even though most reported cases (>85%) originate from East or Southeast Asia (*21, 24, 26*). Patients in our cohort originate from Asia (223), Europe (130), Middle East (48), North Africa (176), North and South America (138), and Sub-Saharan Africa (939) with an equal representation of sexes for each region, except in Sub-Saharan Africa where males are over-represented (SFig. 1E-F). These international TB patients were recruited from Taiwan (Chang Gung University, n=211, age range= 17-94, median age=58), France (Assistance Publique – Hôpitaux de Paris-CO2, n=27, age range =23-70, median age=39), Colombia (University of Antioquia UdeA, n=122, age range=18-59, median age=27) (*41*), Haiti (Center of Global Health Weill Cornell Medical College, n=216, age range=18-59, median age=25), Tanzania (EPFL, n=656, age range=22-70, median age=38), Morocco (Mohammed V University, n= 66, age range=16-70, median age=31) (*42*), or our collection of TB patients from the Laboratory of Human Genetic Infectious Disease composed of largely pediatric and adolescent patients (HGID-INTL, n=356, age range=16-70, median age=14) (SFig. 1G, Supplementary Table 2). The France and Taiwan cohorts, as well as the HGID-INTL collection included patients with clinically severe or atypical TB presentations, including recurrent pulmonary and extrapulmonary disease. Known contacts or infected controls, COVID-19 and MIS-C patients were similarly ethnically diverse (SFig. 1G, Supplementary Table 1).

**Figure 1.**
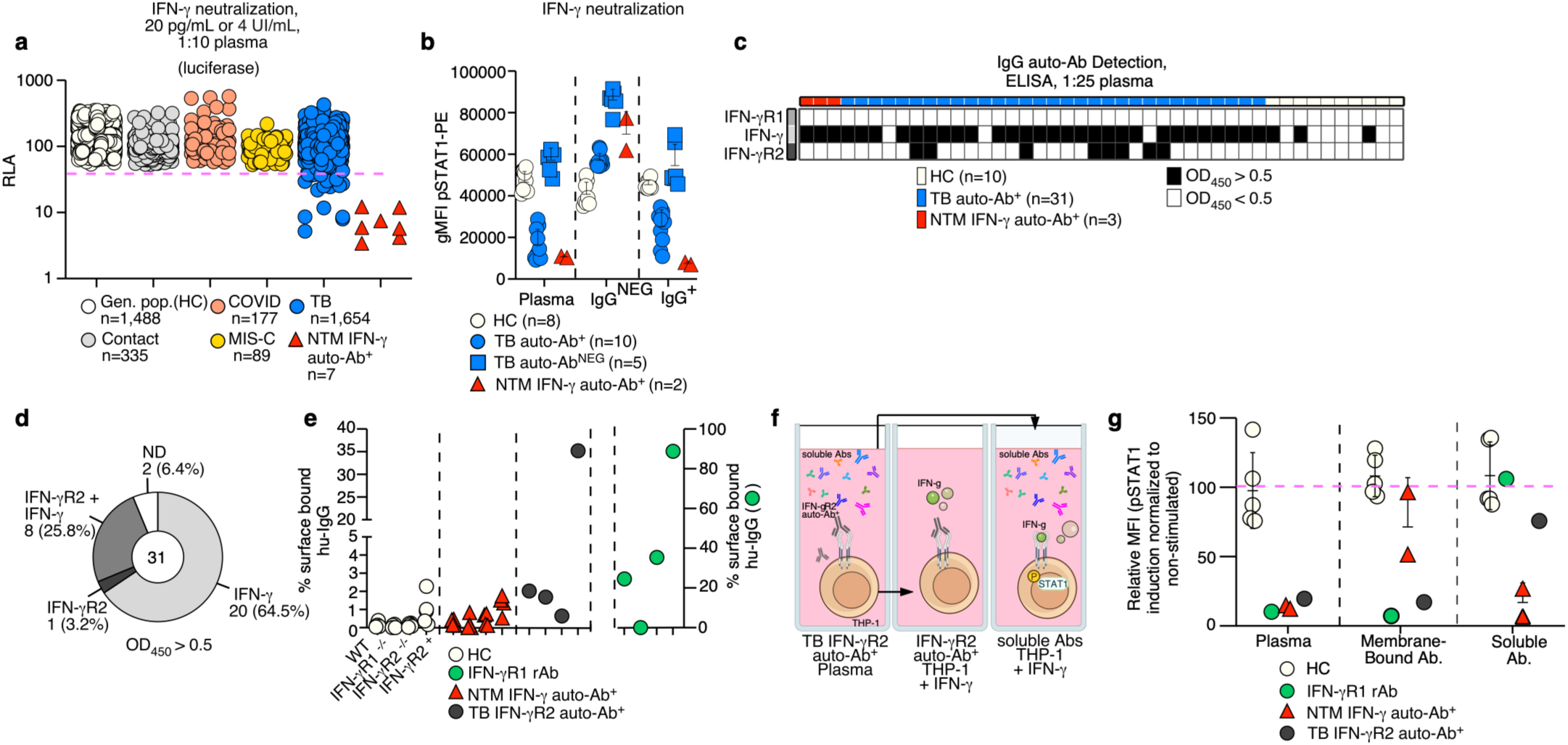
Identification of IFN-γ and IFN-γR2 auto-Abs in TB patients. **(A)** Antigen-agnostic approach for the identification of auto-Abs neutralizing IFN-γ activity from the plasma of serum of TB patients. Gamma interferon activation site (GAS)-specific luciferase neutralization assay showing relative luciferase activity (RLA) following low-dose IFN-γ stimulation (20 pg/mL or 4 UI/mL) in the presence of plasma from the general population (white circles), contact controls (gray circles), NTM-infected patients with IFN-γ auto-Abs (red triangles), COVID patients (orange circles), MIS-C (yellow circles), and TB patients (blue circles). The neutralization threshold (<53% RLA) is defined based on reproducible responses from the general population and contact controls. **(B)** Identification of IgG auto-Abs neutralizing IFN-γ activity by IgG purification and depletion from the plasma or serum of TB patients demonstrating IFN-γ neutralizing activity (<53% RLA, as in A) in TB patient plasma (blue circles) or without IFN-γ neutralizing activity (>53% RLA, as in A) in TB patient plasma (blue squares). Comparisons shown with healthy controls (HC, white) and NTM-infected patients with neutralizing IFN-γ auto-Abs (red triangles). **(C)** ELISA detection of IgG specific for IFN-γ (light gray), IFN-γR1 (gray), and IFN-γR2 (dark gray) in the serum or plasma of the 31 TB patients with neutralizing activity (<53% RLA) identified in (A), compared to HCs and NTM-infected patients with known IFN-γ auto-Abs. **(D)** Distribution of IFN-γ and/or IFN-γR2 IgG among the 31 TB patients with neutralizing activity. **(E)** Flow cytometry measurement of surface-bound IgG using WT, IFN-γR1−/−, IFN-γR2−/−, or IFN-γR2-overexpressing THP-1 cells incubated with plasma from HCs (n=5, white circles), recombinant anti–IFN-γR1 mAb (green circles), a TB patient with IFN-γR2 IgG auto-Abs (n=1, dark gray circles), or NTM-infected patients with IFN-γ IgG auto-Abs (n=4, red triangles). **(F)** Schematic of IFN-γR2 autoantibody antagonism. WT THP-1 cells are first pre-incubated with plasma from a TB patient with IFN-γR2 auto-Abs, allowing surface adsorption of the antibodies. These cells are then stimulated with low-dose IFN-γ (20 pg/mL or 4 UI/mL) (membrane-bound Ab condition). Separately, supernatants from this incubation are transferred to fresh THP-1 cells and stimulated with the same IFN-γ dose (soluble Ab condition). pSTAT1 is assessed in both settings by flow cytometry. **(G)** Flow cytometric measurement of pSTAT1 following conditions as described in (F). Samples include plasma from HCs (n=5, white circles), recombinant anti–IFN-γR1 mAb (green circles), NTM-infected patients with IFN-γ auto-Abs (n=2, red triangles), and a TB patient with IFN-γR2 auto-Abs (n=1, dark gray). For large-scale screening, each TB sample was tested once (A), those samples below the neutralization threshold (<53% RLA) were tested minimally twice. Samples from the general population were also tested at least twice to establish the threshold. The neutralization threshold was defined based on the observation that individuals from the general population did not reproducibly fall below this level. Data represent at least two independent experiments (B, E, G) or three independent experiments (C-D).

### Auto-Abs that neutralize IFN-γ activity in TB patients

The standard procedure for identifying neutralizing IFN-γ auto-Abs involves initial detection by enzyme-linked immunoassays (ELISA), followed by functional testing to validate clinical relevance. However, this procedure has limitations, as low-affinity or epitope-specific auto-Abs may evade detection. To address this, we used a previously described highly sensitive luciferase-based neutralization assay to first assess the functionality of whole plasma or serum from the 1,654 TB patients, 177 COVID-19 patients, 89 MIS-C patients, 335 contact or infected controls, and 1,488 individuals of the general population; seven NTM-infected patients with potently neutralizing auto-Abs against IFN-γ were included as positive controls. As expected, plasma or serum (at a 1:10 dilution) from the positive control group completely neutralized a low physiological dose of IFN-γ (20 pg/mL or 4 UI/mL), while 31 of 1,654 (∼2%) plasma or serum samples from TB patients neutralized ≥53% of the signal derived from this dose of IFN-γ (Fig. 1A). No plasma or serum from the contact or infected controls, nor from individuals in the general population, reproducibly exceeded this threshold (Fig. 1A, SFig. 2A). Neutralization of IFN-γ was not dependent on glycosylation as there was concordance of neutralization between glycosylated and non-glycosylated IFN-γ (SFig. 2B). To determine whether IFN-γ neutralization was IgG-mediated, we fractionated plasma or serum into IgG-depleted and IgG-purified components from ten randomly selected TB samples with neutralizing activity in the initial luciferase screen, five randomly selected TB samples without neutralizing activity, eight healthy controls (HCs), and two NTM-infected patients with known neutralizing anti-IFN-γ auto-Abs. Then using a more physiologically relevant model, we stimulated the monocytic cell line THP-1 with IFN-γ in the absence and presence of fractionated plasma or serum samples, and measured phosphorylated STAT1, reflecting the role of monocytes as primary responders to IFN-γ upon mycobacterial invasion. We found that purified IgG from the five TB patients and three NTM-infected patients effectively mediated IFN-γ neutralization, while purified IgG from HC did not (Fig. 1B). Neutralization was absent in the IgG-depleted fractions. Thus, IgG auto-Abs neutralizing IFN-γ activity are present in approx. 2% of TB patients (Table 1).

**Figure 2.**
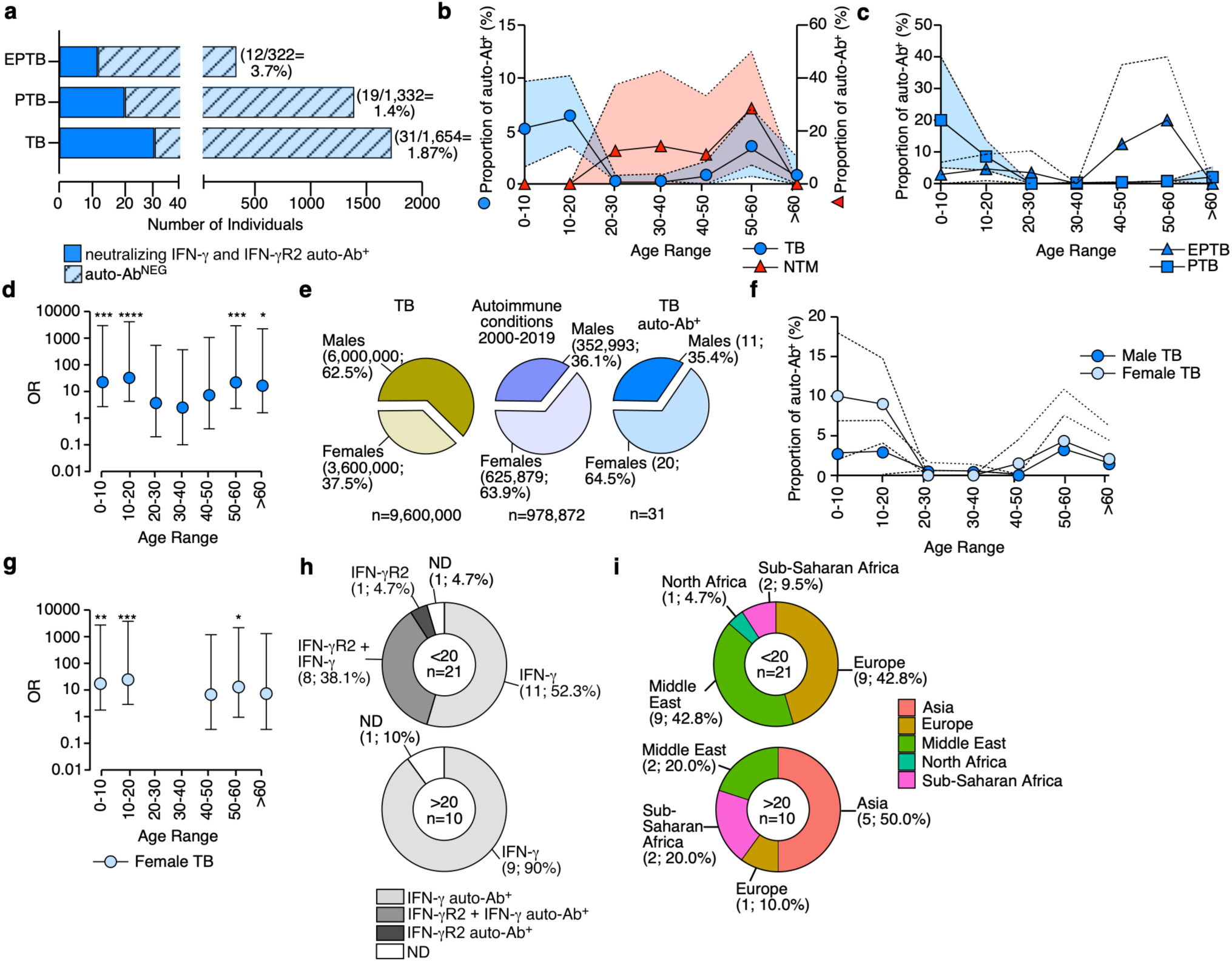
Age, sex, and ethnic distributions of neutralizing IFN-γ and IFN-γR2 auto-Abs among TB patients. **(A)** Frequency of individuals with neutralizing IFN-γ or IFN-γR2 auto-Abs among TB patients (TB), pulmonary TB cases (PTB), and extrapulmonary TB (EPTB). Proportions of neutralizing IFN-γ or IFN-γR2 auto-Abs in those with TB, pulmonary TB (PTB), and extrapulmonary TB (EPTB). **(B)** Age-stratified proportion of individuals with neutralizing IFN-γ or IFN-γR2 auto-Abs among TB patients (blue circles) and patients with environmental mycobacterial (EM) infections (red triangles). Shaded regions reflect the 95% confidence interval per decade of age. **(C)** Age-stratified proportion of individuals with neutralizing IFN-γ or IFN-γR2 auto-Abs among in EPTB (blue triangles) and PTB (blue squares). **(D)** Odds ratio (OR) for presence of neutralizing IFN-γ or IFN-γR2 auto-Abs across age groups in TB patients, relative to healthy controls (HC) and contact controls. Odds ratio and significance determined by Firths logistic regression. **(E)** Sex distribution among individuals with TB and neutralizing IFN-γ and/or IFN-γR2 auto-Abs (n = 31), compared to TB incidence (World Health Organization (WHO) 2023) and across 19 autoimmune diseases from large epidemiologic cohorts (2000–2019). **(F)** Proportion of IFN-γ or IFN-γR2 auto-Abs carrying TB patients stratified by age and sex. Males (blue circles) and females (light blue circles); dotted lines indicate 95% confidence interval per decade of life per sex. **(G)** Odds ratio for IFN-γ or IFN-γR2 auto-Abs in female TB patients across age groups. Odds ratio and 95% confidence intervals determined by Firths logistic regression. **(H)** Distribution of IFN-γ (light grey) versus IFN-γR2 (dark grey) auto-Abs or not detected (ND) (stripes) among individuals under 20 (top) and over 20 years of age (bottom). **(I)** Ethnic distribution of TB patients with neutralizing IFN-γ or IFN-γR2 auto-Abs, stratified by age group (<20 or >20 years). Distributions indicate percentage from each region, colored by region: Asia (red), Europe (purple), Middle East (yellow), North Africa (green), and Sub-Saharan Africa (pink). Statistical significance, OR, and 95% confidence intervals were calculated using Firth’s logistic regression with significance denoted as *p < 0.05, **p ≤ 0.01, ***p ≤ 0.001, ****p ≤ 0.0001, or unmarked for no significance

**Table 1.** Description of the TB patients that carrying auto-Abs neutralizing IFN-γ activity.

| ID | COHORT | AGE | ETHNICITY | SEX | AAB | HLA ALLELE1 | HLA ALLELE2 | TYPE | *DATE |
|---|---|---|---|---|---|---|---|---|---|
| P1 | CGU | 57 | ASIA | M | IFN-γ | DRB1*07:01 | DRB1*16:02 | EPTB | 10/17/14 |
| P2 | CGU | 46 | ASIA | F | IFN-γ | DRB1*09:01 | DRB1*16:02 | EPTB | 9/16/25 |
| P3 | CGU | 51 | ASIA | F | IFN-γ | DRB1*12:01 | DRB1*16:02 | EPTB | 4/18/17 |
| P4 | APHP | 38 | SUB-SAHARAN AFRICA | M | IFN-γ | -- | -- | PTB | 6/27/19 |
| P5 | CGU | 54 | ASIA | F | IFN-γ | DRB1*16:02 | DRB1*16:02 | EPTB | 2/23/21 |
| P6 | HGID | 1 | MIDDLE EAST | M | IFN-γ | -- | -- | EPTB | 7/3/14 |
| P7 | HGID | 15 | MIDDLE EAST | F | IFN-γ | -- | -- | PTB | 3/2/11 |
| P8 | HGID | 65 | ASIA | M | IFN-γ | -- | -- | PTB | 11/18/09 |
| P9 | HGID | 18 | MIDDLE EAST | F | IFN-γ | DRB1*03:01 | DRB1*14:01 | PTB | 3/2/11 |
| P10 | HGID | 16 | MIDDLE EAST | F | IFN-γ | DRB1*03:01 | DRB1*09:01 | PTB | 9/16/10 |
| P11 | HGID | 17 | EUROPE | F | IFN-γ | DRB1*15:01 | DRB1*15:01 | EPTB | 2/1/10 |
| P12 | HGID | 17 | MIDDLE EAST | F | IFN-γ+R2 | DRB1*04:03 | DRB1*16:01 | PTB | 11/18/09 |
| P13 | HGID | 56 | MIDDLE EAST | M | IFN-γ | DRB1*01:15 | DRB1*16:01 | PTB | 11/18/09 |
| P14 | HGID | 15 | MIDDLE EAST | F | R2 | DRB1*12:01 | DRB1*13:01 | PTB | 10/22/14 |
| P15 | HGID | 61 | MIDDLE EAST | M | IFN-γ | DRB1*09:01 | DRB1*12:01 | PTB | 11/18/09 |
| P16 | HGID | 11 | MIDDLE EAST | M | IFN-γ | -- | -- | PTB | 3/16/09 |
| P17 | HGID | 27 | EUROPE | M | IFN-γ | DRB1*11:04 | DRB1*15:02 | EPTB | 7/24/12 |
| P18 | HGID | 13 | EUROPE | F | IFN-γ | DRB1*04:02 | DRB1*07:01 | EPTB | 7/28/10 |
| P19 | HGID | 15 | SUB-SAHARAN AFRICA | M | IFN-γ+R2 | DRB1*13:01 | DRB1*13:02 | EPTB | 10/27/10 |
| P20 | HGID | 15 | MIDDLE EAST | F | IFN-γ | DRB1*12:02 | DRB1*13:01 | PTB | 1/27/10 |
| P21 | HGID | 1 | EUROPE | F | IFN-γ+R2 | DRB1*04:02 | DRB1*15:02 | EPTB | 8/4/04 |
| P22 | HGID | 7 | MIDDLE EAST | F | IFN-γ+R2 | -- | -- | PTB | 3/16/09 |
| P23 | HGID | 17 | EUROPE | F | IFN-γ+R2 | DRB1*03:01 | DRB1*04:02 | PTB | 1/27/16 |
| P24 | APHP | 41 | SUB-SAHARAN AFRICA | F | ND | -- | -- | EPTB | 2/10/20 |
| P25 | HGID | 15 | EUROPE | M | IFN-γ+R2 | DRB1*04:07 | DRB1*11:01 | PTB | 6/16/16 |
| P26 | HGID | 14 | N. AFRICA | F | ND | DRB1*15:01 | DRB1*15:02 | EPTB | 9/28/17 |
| P27 | HGID | 2 | EUROPE | F | IFN-γ | DRB1*15:02 | DRB1*03:01 | PTB | 8/18/15 |
| P28 | HGID | 2 | EUROPE | M | IFN-γ+R2 | -- | -- | PTB | 11/7/16 |
| P29 | HGID | 15 | SUB-SAHARAN AFRICA | F | IFN-γ | DRB1*13:02 | DRB1*13:03 | EPTB | 3/24/21 |
| P30 | HGID | 8 | EUROPE | F | IFN-γ | -- | -- | PTB | 3/16/09 |
| P31 | HGID | 20 | MIDDLE EAST | F | IFN-γ+R2 | -- | -- | PTB | 4/1/11 |

\*Date reflects the sampling time point and timing of diagnosis.

### IFN-γ and/or IFN-γR2 auto-Abs are detected in TB patients with IgG-mediated IFN-γ neutralization

Initially screening by neutralization is an antigen-agnostic approach for identifying patients who may harbor potentially pathogenic auto-Abs. While potently neutralizing auto-Abs targeting IFN-γ are widely understood to underlie infections with NTM, naturally occurring auto-Abs to IFN-γR2 have also been documented, though their clinical significance is currently unknown (*40*). Therefore, to identify the specificity of the neutralizing IgG auto-Abs, we expanded detection by ELISA beyond IFN-γ to also include IFN-γR1 and IFN-γR2 as potential targets for the neutralization of IFN-γ activity. As previously described, low levels of IFN-γ auto-Abs - albeit non-neutralizing - could be detected in serum from healthy individuals (*31*), whereas auto-Abs against neither IFN-γR1 nor IFN-γR2 could be detected in healthy controls (HC). Of the 31 TB patients previously identified, 20 harbored circulating IgG auto-Abs exclusively against IFN-γ (optical density, OD > 0.5) (Fig. 1C-D); one had IgG auto-Abs strictly against IFN-γR2 (Fig. 1C-D); and 8 had IgG auto-Abs against both IFN-γ and IFN-γR2 (Fig. 1C-D). The remaining two TB patients had no detectable IgG auto-Abs against IFN-γ, IFN-γR1 or IFN-γR2. Despite this, we confirmed that IFN-γ neutralization in these individuals was nonetheless mediated by IgG rather than other immunoglobulin (Ig) isotypes, including IgM and IgA (Fig. 1C-D, SFig. 2C). IFN-γ neutralization by serum or plasma with detectable anti-IFN-γR2 IgG was also confirmed to be IgG-mediated (SFig. 2D). For additional validation of the IFN-γR2 IgG auto-Abs, we incubated wild type (WT), *IFNGR2* knockout (KO), or IFN-γR2-overexpressing Fc-receptor-blocked THP-1 cells in the presence of plasma or serum from a TB patient harboring IFN-γR2 IgG auto-Abs, or NTM-infected patients with circulating IFN-γ IgG auto-Abs, or HC. Expression levels of IFN-γR1 and IFN-γR2 on each cell line was validated by flow cytometry (SFig. 2E). Membrane-bound IgG was then captured by a fluorescent anti-human IgG and analyzed by flow cytometry. Consistent with our prior results, membrane-bound IgG was only detectable when the WT Fc-receptor-blocked THP-1 cells were incubated with plasma from a TB patient harboring IFN-γR2 IgG auto-Abs (Fig. 1E; SFig. 2F). Membrane-bound IgG was elevated upon IFN-γR2 overexpression and lost in the absence of IFN-γR2 further validating the specificity of the IFN-γR2 IgG auto-Abs from the TB patient (Fig. 1E; SFig. 2F). Therefore, IFN-γ and/or IFN-γR2 IgG auto-Abs are detected in the plasma or serum of TB patients whose IgG demonstrates neutralization of IFN-γ activity.

### IFN-γR2 auto-Abs in TB patients are antagonizing

Next, we sought to validate that the IFN-γR2 IgG auto-Abs were neutralizing in TB patients. To do this, we pre-incubated plasma from a TB patient harboring IFN-γR2 IgG auto-Abs, NTM-infected patients harboring neutralizing IFN-γ IgG auto-Abs, healthy controls (HC), or antagonistic IFN-γR1 mAbs, together with IFN-γ-responsive THP-1 cells. Following pre-incubation, we centrifuged the samples to pellet the THP-1 cells. Any auto-Abs capable of binding membrane-bound targets, such as IFN-γR2, would be adsorbed on the surface of the pelleted cells, whereas the supernatant post-adsorption would not abrogate the response to IFN-γ (Fig. 1F). We then stimulated the adsorbed THP-1 cells with a low dose of IFN-γ (20 pg/mL or 4 UI/mL) or non-adsorbed THP-1 cells in the presence of the previously collected supernatant and a low dose of IFN-γ (20 pg/mL or 4 UI/mL) and measured phosphorylated STAT1 by flow cytometry. Interestingly, the adsorbed THP-1 cells failed to respond to IFN-γ, whereas THP-1 cells exposed only to post-absorption supernatants retained their ability to respond to IFN-γ suggesting that the IFN-γR2 IgG auto-Abs from the TB patient were neutralizing (Fig. 1G). As expected, soluble IFN-γ auto-Abs from NTM-infected patients as well as antagonistic IFN-γR1 mAbs neutralized responses to IFN-γ, whereas plasma or serum from HC had no effect. Therefore, IFN-γR2 IgG auto-Abs detected in the plasma or serum of TB patients can be effectively block IFN-γ-induced signaling.

### IFN-γ auto-Abs induced upon IFN-γ autoimmunization are not neutralizing

Naturally occurring though non-neutralising IFN-γ auto-Abs have been documented in a significant proportion (∼30%) of healthy individuals (*31*), with elevated titers observed in cases of severe viral infections or autoimmune conditions, such as systemic lupus erythematosus (SLE)(*43–45*). Nonetheless, we considered that IFN-γ and/or IFN-γR2 IgG auto-Abs observed in TB patients may be a consequence of increased endogenous production of IFN-γ in response to Mtb infection rather than the causal determinants of the disease. To test this, we screened 28 MSMD patients with confirmed complete IFN-γR1 deficiency. Unable to respond to and utilize endogenous IFN-γ, these patients represent a model of high-dose IFN-γ autoimmunization occurring in natura(*^46^*). Consistent with prior reports, these patients demonstrate high levels of IFN-γ in the serum/plasma (280 pg/mL-8 ng/mL) (SFig. 2G). Interestingly, we observed elevated levels of IFN-γ IgG auto-Abs in IFN-γR1-deficient patients’ serum relative to healthy controls (HCs), similar to levels seen in NTM-infected patients with neutralizing IFN-γ auto-Abs (SFig. 2G). However, the auto-Abs from IFN-γR1-deficient patients were unable to neutralize even a low physiological dose of IFN-γ (SFig. 2G). Therefore, consistent with prior reports, non-neutralizing IFN-γ auto-Abs can be induced upon IFN-γ autoimmunization, yet neither endogenous IFN-γ nor mycobacterial infection are sufficient to promote acquisition of IFN-γ neutralizing activity.

### Neutralizing IFN-γ and/or IFN-γR2 auto-Abs are prevalent and pathogenic in TB patients

TB follows a classic “U-shaped” prevalence curve, with young children and the elderly being the most susceptible (*47*). Accordingly, we investigated the overall prevalence and relative risk of the autoimmune phenocopy of TB with respect to its presentation and decade of life. Among 31 TB patients harboring neutralizing IFN-γ and/or IFN-γR2 auto-Abs, the overall prevalence was (31/1,654) 1.87% (Fig. 2A). Stratified by clinical presentation, prevalence was 1.4% in PTB and 3.9% in EPTB. The global prevalence of auto-Abs was highest in the first two decades of life - 5.69% in children aged 0–10 years and 6.66% in adolescents aged 10–20 years, before declining to 0.27% in adults over 20 years. A secondary rise occurred among adults aged 50–60 years (3.57%), followed by a decline in those over 60 years (0.84%) (Fig. 2B). This bimodal age distribution contrasts with the autoimmune phenocopy of MSMD, where neutralizing IFN-γ auto-Abs are observed only in adults (median age 55 yrs, approximately 87.6% between 40–87 years) (Fig. 2B) (*25, 31*). PTB is the predominant form of TB across all ages, while EPTB is more common in young children (*36*). Strikingly, in contrast to this age-dependent distribution of EPTB, these auto-Abs were identified in rare adult cases of EPTB—1 of 10 (10%) individuals aged 40–50 years and in 3 of 18 (16.6%) individuals aged 50–60 years (Fig. 2C). Among PTB cases, auto-Ab prevalence was highest in children aged 0–10 years (17.4%) and adolescents aged 10–20 years (7.3%). We then assessed the overall relative risk of TB among individuals harboring neutralizing auto-Abs against IFN-γ and/or IFN-γR2, adjusting for sex and age. Overall, these auto-Abs were associated with a markedly increased risk of TB when compared with controls [odds ratio (OR) = 86.32, P=9.24E-13] (Fig. 2D; Table 2). An age-stratified analysis revealed a bimodal-distribution - strongest associations in the first two decades of life [0–10: OR = 17.71, P= 0.004; 10–20 years: OR = 32.45, P=2.46E-5], followed by significant risk observed in older adults aged 50–60 years [OR = 21.94, P=0.004] and over 60 years [OR = 16.58, P=0.01] (Fig. 2D; Table 2). Thus, we define an autoimmune disruption of IFN-γ immunity of TB susceptibility marked by an age-dependent, bimodal distribution, contrasting with the adult-onset of IFN-γ auto-Abs underlying infections with NTM.

**Table 2.** Odds ratios for IFN-γ-neutralizing auto-Abs in individuals with TB, estimated using Firth bias-corrected logistic regression with adjustment for age and sex.

| AGE RANGE | OR [95% CI] | P VALUE |
|---|---|---|
| [0,70] | 86.32 [5.0-1476.8] | 9.24E-13 |
| [0,70]<sup>*</sup> | 26.87 [3.79-3,404.82] | 1.92E-05 |
| (0-10] | 17.71 [2.0-2318.9] | 0.00481395 |
| (10-20] | 32.45 [4.3-4154.3] | 2.46E-05 |
| (20-30] | 3.68 [0.2-538.9] | 0.3875168 |
| (30-40] | 2.51 [0.1-367.7] | 0.54823793 |
| (40-50] | 7.28 [0.4-1067.9] | 0.18312344 |
| (50-60] | 21.94 [2.3-2918.7] | 0.00448977 |
| (60-70] | 16.58 [1.6-2239.1] | 0.01661225 |

*Odds ratios were estimated by Firth bias-corrected logistic regression comparing individuals with tuberculosis to the general population and contact controls, with adjustment for age and sex. Firth correction was used to estimate finite ORs and confidence intervals despite the absence of auto-Ab carriers in some age strata.*
<sup>\*</sup> *Estimated using TB-exposed contact controls only.*

### A marked female predominance in the autoimmune disruption of IFN-γ immunity

Males bear a disproportionate burden of TB, when compared with females, whereas autoimmunity largely exhibits a female preponderance(*36*). Notably, we observed a higher proportion of female TB patients harboring neutralizing IFN-γ or IFN-γR2 auto-Abs (62.5%), reflecting the female prevalence typical of autoimmune conditions rather than the usual male predominance of TB (Fig. 2E). No sex disparity has been documented for neutralizing IFN-γ auto-Abs underlying infections with EM. In contrast, among TB patients harboring these auto-Abs, there is a female predominance (66.6%). Notably, there was a higher proportion of females below 20 years of age, though the effect was not considered significant relative to their male’s counterpart (Fig. 2F). This female predominance, however, declined in adulthood (Fig. 2F). We then assessed the relative risk of having TB for females harboring auto-Abs against IFN-γ and/or IFN-γR2 globally or with respect to age. Consistent with the observed female overrepresentation, we found the strongest association was for females in the first two decades of life and this association diminished in adulthood [0-10 years: OR=14.8, P=0.01645; 10-20 years: OR=25.31, P=0.00031] (Table 3; Fig. 2G). No significant association was found for males for any decade of age (Table 3). Therefore, the autoimmune disruption of IFN-γ immunity follows a distinct sex- and age-dependent pattern, with a pronounced female predominance that is most evident in early life.

**Table 3.** Odds ratios for IFN-γ-neutralizing auto-Abs in males or females with TB, estimated using Firth bias-corrected logistic regression with adjustment for age and sex.

| SEX | AGE RANGE | OR [95% CI] | P VALUE |
|---|---|---|---|
| F | (0-10] | 14.80 [1.52-1978.96] | 0.01645241 |
|  | (10-20] | 25.31 [3.2-3262.7] | 0.00031068 |
|  | (40-50] | 7.28 [0.4-1067.9] | 0.18312344 |
|  | (50-60] | 13.76 [1.1-1912.9] | 0.04206263 |
|  | (60-70] | 7.94 [0.4-1174.5] | 0.16748057 |
| M | (0-10] | 5.9 [0.5-818.4] | 0.18286221 |
|  | (10-20] | 8.19 [0.9-1091.5] | 0.07167755 |
|  | (20-30] | 3.68 [0.2-538.9] | 0.3875168 |
|  | (30-40] | 2.51 [0.1-367.7] | 0.54823793 |
|  | (50-60] | 10.68 [0.9-1479.3] | 0.06685687 |
|  | (60-70] | 11.24 [0.9-1562.7] | 0.06243891 |

*Odds ratios were estimated by Firth bias-corrected logistic regression comparing males or females with tuberculosis to the general population and contact controls, with adjustment for age and sex. Firth correction was used to estimate finite ORs and confidence intervals despite the absence of auto-Ab carriers in some age strata.*

### Distinct age and ethnic distributions of neutralizing IFN-γ and IFN-γR2 auto-Abs in TB

Having established an age-dependent, bimodal distribution of neutralizing auto-Abs in TB, we next examined whether auto-Ab specificity correlated with age and ethnicity. Prior studies have reported a geographic bias for neutralizing IFN-γ auto-Abs - predominantly affecting adults from East and Southeast Asia (*21, 24, 26*) - while IFN-γR2 auto-Abs have no known ethnic association. Since we observed a marked decline in overall auto-Ab prevalence after early adulthood, and the strongest disease associations within the first two decades of life, we selected 20 years of age as a biologically meaningful threshold. Notably, IFN-γR2 auto-Abs were found exclusively in individuals under 20 years, comprising a significant proportion of auto-Ab-positive cases in this group (38%, Fig. 2H). In contrast, individuals over 20 years of age harbored only neutralizing IFN-γ auto-Abs. We then evaluated the relative risk of TB by auto-Ab specificity: neutralizing IFN-γ auto-Abs were associated with TB across age groups [0–20 years: OR = 14.42, P=0.004; 20–60 years: OR = 23.78, P=0.0006], whereas IFN-γR2 auto-Abs were restricted to early life [0–20 years: OR = 20.78, P=0.001], with no significant association beyond this age. Given these age-specific patterns, we next assessed whether patient ancestry aligned with auto-Ab specificity. Consistent with historical reports, many adults with IFN-γ auto-Abs were of East or Southeast Asian descent(*21, 24, 26*) (Fig 2I, Table 1). In contrast, patients under 20 years - including all individuals with IFN-γR2 auto-Abs—were primarily from the Middle East and Europe (Fig. 2I, Table 1). Therefore, these findings reveal distinct demographic distributions of neutralizing auto-Abs in TB: IFN-γ auto-Abs are found across ages but predominate in East or Southeast Asian adults, while IFN-γR2 auto-Abs appear to be confined to younger patients of Middle Eastern and European origin.

### The composition of leukocytes essential for anti-mycobacterial immunity are intact in TB patients harboring neutralizing IFN-γ or IFN-γR2 auto-Abs

The cellular circuitry for the control of mycobacterial disease relies on mononuclear phagocytes such as dendritic cells and macrophages, which produce IL-12, IL-23, and ISG15 to stimulate lymphocytes to produce IFN-γ(*48*). These lymphocytes - including CD4^+^CCR6^+^Th1 (Th1*) cells, CD4^+^CCR6^-^Th1 cells, natural killer (NK) cells, and other innate-like lymphocytes - produce IFN-γ(*48*) which activates myeloid cells to mount an antimicrobial response (*49*). Thus far, we have assessed the capacity of the plasma/serum of TB patients to neutralize IFN-γ activity *in vitro*. However, we next sought to determine the effects of these auto-Abs *in vivo* at the onset of disease or at least at the time the patient was symptomatic. To do this we first studied the cellular basis of mycobacterial disease in TB patients harboring IFN-γ and/or IFN-γR2 auto-Abs by evaluating the composition of their peripheral blood mononuclear cells (PBMCs). We compared these cells with PBMCs from healthy controls and patients with NTM infection due to potently neutralizing IFN-γ auto-Abs. Consistent with no apparent primary immunodeficiency, flow cytometric immunophenotyping showed normal proportions of blood cells for both myeloid and lymphoid leukocyte subsets, including purely adaptive T cells (CD4^+^ T, CD8^+^ T, and their subsets), innate-like adaptive T cells (γδ T, mucosal associated invariant T, and invariant NKT), innate lymphoid cells (NK, innate lymphoid cell progenitors [ILCP], and ILC2), monocytes, and dendritic cells in TB patients with IFN-γ and/or IFN-γR2 auto-Abs (SFig. 3A). Therefore, the normal leukocyte distributions in these patients exclude developmental cellular defects, underscoring that neutralizing IFN-γ/IFN-γR2 auto-Abs alone underlie their impaired IFN-γ immunity.

**Figure 3.**
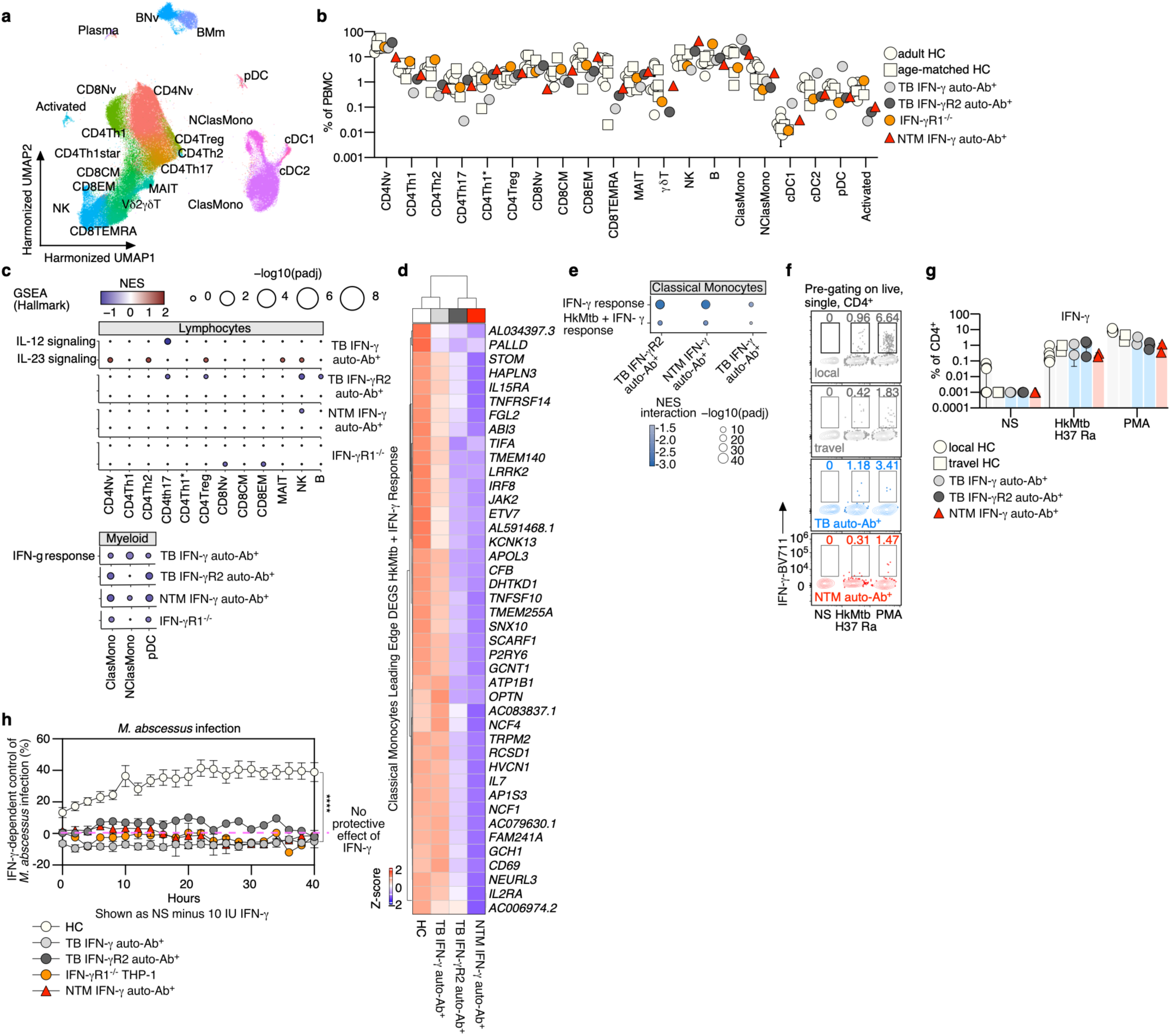
Intact cellular antimycobacterial defense and identification of IFN-γ and/or IFN-γR2 auto-Abs as the sole factor underlying defects in IFN-γ immunity. **(A)** Single-cell RNA-seq UMAP projection of PBMC from healthy controls (HC, n=7), age-matched HC (n=3), TB patients with IFN-γ (n=2) or IFN-γR2 (n=2) auto-Abs, NTM-infected with IFN-γ auto-Abs patient (n=2) and IFN-γR1 deficient patient (n=1). **(B)** Frequencies of annotated cell populations from (B) shown as a proportion of total PBMCs across individuals in each group. HC (white circles), age-matched HC (white squares), TB patients with neutralizing IFN-γ auto-Abs (light grey circles), IFN-γR2 auto-Abs (dark gray circles), NTM-infected patients with IFN-γ auto-Abs (red triangles), and an IFN-γR1 deficient patient (orange circles). **(C)** Gene set enrichment analysis (GSEA) of the IL-12, IL-23, and IFN-γ signaling pathways across immune populations. Circle size denotes statistical significance (–log₁₀ adjusted p value), and color scale reflects normalized enrichment score (NES). Subsets are grouped by lineage (lymphoid vs. myeloid). (D) Heatmap of genes comprising the HKMTb- and IFN-γ–responsive gene set, defined by the intersection of significant DEGs from IFN-γ–stimulated and HKMTb-stimulated Classical Monocytes (adjusted p-value < 0.05, |log₂FC| > 1.5). Values represent row-normalized (z-scored) log₂ fold changes from IFN-γ versus unstimulated comparisons across genotypes. Rows and columns are hierarchically clustered. (E) Gene set enrichment analysis (GSEA) of the HkMtb- and IFN-γ–responsive genes in classical monocytes. Circle size denotes statistical significance (–log₁₀ adjusted p value), and color scale reflects normalized enrichment score (NES) relative to healthy controls. (F) Representative flow cytometry plots of CD4⁺ T cells left unstimulated or stimulated with HkMtb or PMA, analyzed 36 hours post-stimulation in local controls (n=8), travel controls (n=2), TB patients with IFN-γ auto-Abs (n=3) or IFN-γR2 auto-Abs (n=2), and NTM-infected patients (n=2). On the log₁₀ scale, zero values were assigned a fixed value below the lowest measured positive response. (G) Frequency of IFN-γ^—^producing CD4^+^ T cells left unstimulated or stimulated with HkMtb or PMA, analyzed 36 hours post-stimulation in local controls (n=8), travel controls (n=2), TB patients with IFN-γ auto-Abs (n=3) or IFN-γR2 auto-Abs (n=2), and NTM-infected patients (n=2). (H) PMA-differentiated THP-1 macrophages were infected with *M. abscessus* and cultured in the presence or absence of 10 IU of IFN-γ, with addition of sera from healthy controls (HC, white, n=6), TB patients harboring IFN-γ or IFN-γR2 auto-Abs (TB IFN-γ auto-Ab⁺, light grey, n=9; TB IFN-γR2 auto-Ab⁺, dark grey, n=1), patients with NTM disease IFN-γ auto-Abs (NTM auto-Ab⁺, red, n=2), or IFNγR1⁻/⁻ THP-1 cells (orange, n=1). Infection was quantified over 40 hours at 2-hour intervals as the frequency of infected cells. IFN-γ–mediated protection was calculated at each time point as the difference in infection frequency between unstimulated and IFN-γ–stimulated conditions (Δ infection frequency, non-stimulated − +IFN-γ). Normalized enrichment scores (NES) and adjusted *p* values were computed using the GSEA algorithm, and statistical significance was assessed using Benjamini-Hochberg FDR correction in (D). Multiple unpaired t tests with false discovery rate correction; significance shown at 40 h only; TB IFN-γ auto-Ab versus HC was significant at all time points (H). Significance denoted as *p < 0.05, **p ≤ 0.01, ***p ≤ 0.001, ****p ≤ 0.0001, or unmarked for no significance

### Neutralizing auto-Abs against IFN-γ or IFN-γR2 impair IFN-γ responsiveness *in vivo* despite intact cellular anti-mycobacterial immunity

Given that the distributions of myeloid and lymphoid cell subsets were intact, we then hypothesized that these auto-Abs would impair responses to IFN-γ *in vivo*. To test this, we searched for impaired IFN-γ signatures by performing single-cell RNA-sequencing (scRNA-seq) on PBMCs from two TB patients with IFN-γ auto-Abs, two TB patients IFN-γR2 auto-Abs, two NTM-infected patients due to potently neutralizing IFN-γ auto-Abs, and one IFN-γR1 deficient patient. Consistent with the immunophenotyping results, clustering analysis of the scRNA-seq data revealed intact numbers of the 20 discrete leukocyte subsets detected in TB patients with IFN-γ and/or IFN-γR2 auto-Abs (Fig. 3A-B). Classical monocytes from the TB patients with IFN-γ and/or IFN-γR2 auto-Abs and the NTM-infected patients with IFN-γ auto-Abs demonstrated downregulation of genes induced by IFN-γ, similar to the IFN-γR1 deficient patient (Fig. 3C). Additionally, genes involved in IL-12 and IL-23-responsiveness appeared intact in Th1, Th1*, and MAIT cells indicating that IFN-γ production was preserved in these patients (Fig. 3C). This suggested that despite intact IFN-γ production by lymphoid cells, myeloid cells were unresponsive to its stimulatory effects.

To determine if auto-Abs were the sole factor for compromising IFN-γ-mediated immunity in intact myeloid cells, we stimulated PBMCs from healthy controls with low-dose IFN-γ in the absence or presence of patients’ plasma/serum and performed scRNA-seq. In the absence of the TB patients’ plasma/serum IFN-γ stimulated genes were normally induced. However, the presence of the TB patients’ plasma/serum compromised this response and even more so with NTM-infected patient serum (SFig. 3B). Furthermore, we observed a similar effect of patient plasma on heat-killed Mtb–induced IFN-γ–stimulated gene expression; this gene set was significantly downregulated by patient plasma compared to healthy control plasma (Fig. 3D-E). To evaluate whether TB patients’ cells retained intact IFN-γ immunity, we stimulated them with BCG in the presence of either IFN-γ or IL-12. IFN-γ enhanced IL-12p70 production (SFig. 3C), while IL-12 stimulated IFN-γ secretion by peripheral leukocytes from TB patients harboring IFN-γ and/or IFN-γR2 auto-Abs to levels comparable to those of healthy controls (Fig. 3D). Mtb–specific CD4⁺ T cell responses were also intact (Fig. 3F-G). However, plasma from TB patients containing neutralizing IFN-γ or IFN-γR2 auto-Abs impaired IFN-γ–mediated control of *M. abscessus* infection, establishing the auto-Ab-containing serum as the direct cause of disrupted IFN-γ immunity (Fig. 3H). Additionally, no auto-Abs neutralizing IL-12, IL-23, TNF, or GM-CSF were detected (*50–52*) (SFig. 3E-H). Therefore, our analysis suggests TB patients with neutralizing IFN-γ and/or IFN-γR2 auto-Abs have intact cellular anti-mycobacterial immunity, and that their disease is a consequence of humoral, auto-Ab-mediated disruption of IFN-γ immunity.

### Distinct B cell dysregulation and auto-Ab profiles in TB patients with IFN-γ and IFN-γR2 auto-Abs

Perturbations in immune tolerance can result in B cell dysregulation, characterized by the aberrant expansion of distinct B cell subsets and shifts in antibody repertoires, including the emergence of pathogenic auto-Abs(*53, 54*). Given the sex bias among TB patients harboring neutralizing IFN-γ and/or IFN-γR2 auto-Abs - reflected in many autoimmune conditions - and that auto-Abs may arise from a breach in tolerance(*53–55*), we investigated the composition of the B cell compartment of TB patients. Total B cell frequencies in both TB and NTM-infected patients fell within the range observed in age-matched healthy controls (Fig. 4A-C). TB patients harboring IFN-γ auto-Abs exhibited B cell profiles largely comparable to age-matched healthy controls (Fig. 4A-C, SFig. 4A). In contrast, the TB patients with IFN-γR2 auto-Abs exhibited a shift in B cell composition, marked by the significant expansion of the double negative 2 (CD27^neg^IgD^neg^IgM^neg^IgD^neg^CD21^lo^CD11^+^, DN2) subset and a reduction of B memory cells (Bmem) - also seen in individuals with Down syndrome(*40*) - though notably without elevated proinflammatory cytokine levels (Fig. 4A-C, SFig. 4B). Similar to TB patients with IFN-γR2 auto-Abs, the NTM-infected patients with IFN-γ auto-Abs showed a comparatively increased abundance of DN2 B-cells (Fig. 4A-C, SFig. 4B). The altered B cell compartment observed in NTM-infected patients (36-53 years) may reflect age rather than dysregulation, resembling that of aged healthy adults (32–57 years) (Fig. 4A-C, SFig. 4B). In contrast, TB patients with IFN-γR2 auto-Abs (15 years) exhibit similar B cell perturbations, which are not seen in TB patients with IFN-γ auto-Abs (17-20 years) nor in healthy age-matched controls (15-29 years), indicating that these disruptions are not attributable to TB nor age alone (Fig. 4A-C, SFig. 4B). Together, these findings suggest that the global B cell compartment in TB patients with IFN-γR2 auto-Abs is altered, independently of age or infection.

**Figure 4.**
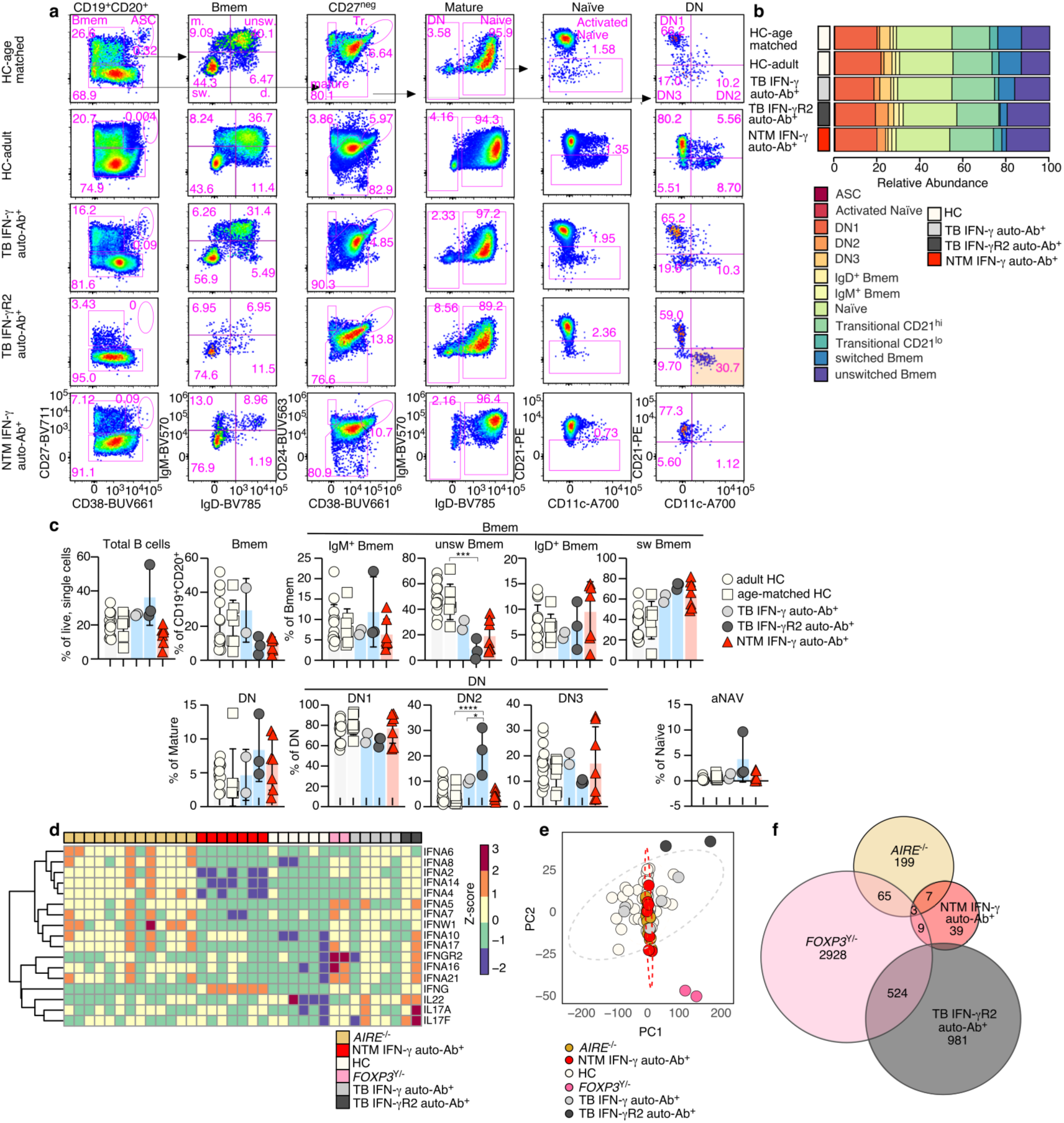
Expansion of DN2 B cells and auto-Ab reactivities in TB patients with neutralizing IFN-γR2 auto-Abs. **(A)** Representative flow cytometry plots of peripheral B cell subsets in age-matched healthy controls (HC, 15-29 years; n=7), adult HC (32-57 years; n=14), TB patients with IFN-γ auto-Abs (17-20 years, n=2), TB patients with IFN-γR2 auto-Abs (15 years, n=2), and NTM-infected patients with IFN-γ auto-Abs (36-53 years, n=5). In orange highlights, DN2 B cells in a representative TB patient with IFN-γR2 auto-Abs. **(B)** Composite bar plots of relative abundance B cell subset by group. HC (white), TB patients with IFN-γ auto-Abs (light grey), TB patients with IFN-γR2 auto-Abs (dark grey), and NTM-infected patients with IFN-γ auto-Abs (red). **(C)** Quantification of Bmem subsets, activated naïve (aNAV), and double negative 2 (DN2) B cells as a frequencies of parent (A-B). **(D)** Heatmap and hierarchical clustering of serum IgG autoreactivity against cytokines in patients with AIRE deficiency (*AIRE*^-/-^, n=13, yellow)(*56*), FOXP3 deficiency (*FOXP3*^Y/-^, n=2, pink)(*40*), TB with IFN-γ (n=5, light grey) or IFN-γR2 auto-Abs (n=2, dark grey), NTM-infected with IFN-γ auto-Abs (n=7, red), and representative HC (n=6, white). **(E)** PCA analysis of the broad IgG auto-Ab repertoire for patients with AIRE deficiency (*AIRE*^-/-^, n=13, yellow), FOXP3 deficiency (*FOXP3*^Y/-^, n=2, pink), TB with IFN-γ (n=5, light grey) or IFN-γR2 auto-Abs (n=2, dark grey), NTM-infected with IFN-γ auto-Abs (n=7, red), and HC (n=27, white). **(F)** Venn diagram displaying broad auto-Ab repertoire per group, targets were significantly enriched relative to healthy controls. Statistical comparisons were performed using one-way ANOVA with Tukey’s correction for multiple comparisons. Adjusted *p* values are shown for key pairwise contrasts. All comparisons are corrected for multiple testing within the family. significance denoted as *p < 0.05, **p ≤ 0.01, ***p ≤ 0.001, ****p ≤ 0.0001, or left unmarked as comparison was not central to the interpretation.

### Auto-Ab repertoire of patients with auto-Abs to IFN-γ and/or IFN-γR2

Despite alterations in the B cell compartment of TB patients with IFN-γR2 auto-Abs, humoral immunity appeared intact. Plasma/serum levels of IgG subclasses, IgM, and IgA were similar to healthy controls, consistent with the lack of recurrent bacterial infections characteristic of B cell deficiencies (SFig. 4C). Additionally, patient B cells responded normally to both T-dependent and T-independent stimulation (SFig. 4D-E). We next examined the breadth of auto-Abs using HuProt, a proteome-wide array of over 20,000 human proteins, many in native conformation. This analysis largely confirmed expected associations between pathogenic anti-cytokine auto-Abs and the clinical phenotypes of TB and NTM-infected patients, as well as those with monogenic defects in T cell tolerance (deleterious variants in *AIRE* causing APECED, or in *FOXP3* causing IPEX), or healthy controls (Fig. 4D) (*40, 56*). Intriguingly, individuals with FOXP3 deficiency also harbored high levels of IFN-γR2 auto-Abs corresponding to neutralizing low physiological doses of IFN-γ (Fig. 4D, SFig. 4F). However, TB patients with these auto-Abs had intact circulating Treg frequencies, and whole-exome sequencing (WES) revealed no obvious genetic lesions affecting *FOXP3* (SFig. 4G).

Extending beyond known cytokine targets, we defined marked auto-Abs by identifying targets significantly enriched relative to healthy controls. Principal component analysis (PCA) revealed that NTM-infected and AIRE-deficient APECED patients clustered closely together, whereas TB patients with IFN-γR2 auto-Abs formed more distinct clusters (Fig. 4E). Furthermore, TB patients with IFN-γR2 auto-Abs demonstrated a greater degree of overlap with FOXP3-deficient IPEX patients, when compared with AIRE-deficient patients. (Fig. 4F). Moreover, although significantly enriched auto-Abs targeted additional immune molecules that could be implicated in antimycobacterial host defense, including TNFR2 and GM-CSF, we detected no corresponding functional neutralization of TNF or GM-CSF responses, supporting IFN-γ and IFN-γR2 auto-Abs as the principal functionally relevant autoreactivities in these individuals (Supplementary Tables 3 and 4; SFig. 3E-H). These findings suggest that potently neutralizing IFN-γ auto-Abs underlying NTM infections likely arise from T cell–dependent breaches in tolerance, whereas the distinct autoreactive profiles observed in TB patients - particularly those with IFN-γR2 auto-Abs - may indicate a divergent mechanism of B-cell dysregulation.

### HLA-DRB1*15:02 and *16:02 stratify clinical severity among patients with IFN-γ auto-Abs

The only known genetic factor strongly associated with neutralizing auto-Abs to IFN-γ are two MHC class II alleles, HLA-DRB1*15:02 and 16:02, which are found in nearly all patients with NTM disease due to these auto-Abs(*27–30*). Therefore, we evaluated whether these alleles influence the quality of IFN-γ auto-Abs and, ultimately, the severity of mycobacterial disease. To this end, we analyzed HLA genotypes in 66 NTM-infected patients with potently neutralizing IFN-γ auto-Abs and 19 TB patients carrying IFN-γ auto-Abs (Table 1). These alleles were highly enriched among NTM-infected patients of Asian ancestry (59 of the 63 patients, 93%, Fig. 5A), but notably, of the rare ethnically diverse NTM-infected patients only 2 of the 4 (50%) carried one of the alleles, which is more similar to that observed in the ethnically diverse TB patients (3 of the 12, 25%, Fig. 5A). Consistent with the strong allele–ancestry concordance observed in Asian NTM cases, HLA-DRB1*15:02 and/or HLA-DRB1*16:02 carriage was largely confined to TB patients of Asian descent (4 of the 4, 100%, OR=46.2, P=0.0007, Fig. 5A, Table 4). Moreover, these TB patients not only share the ethnic and HLA profile of NTM-infected individuals but also fall within their typical age range (median age 46 years), whereas non-carriers were younger (median age 16.5 years) (Fig. 5B). Carriers also frequently displayed severe EPTB (6 of the 7, 85.7%) relative to non-carriers (4 of the 12, 33.3%) (Fig. 5C). No HLA alleles were significantly enriched among those that harbored auto-Abs against IFN-γR2. Collectively, these data indicate that HLA-DRB1*15:02/*16:02 define a genetically and clinically distinct subset of IFN-γ auto-Ab–driven NTM disease and/or TB.

**Figure 5.**
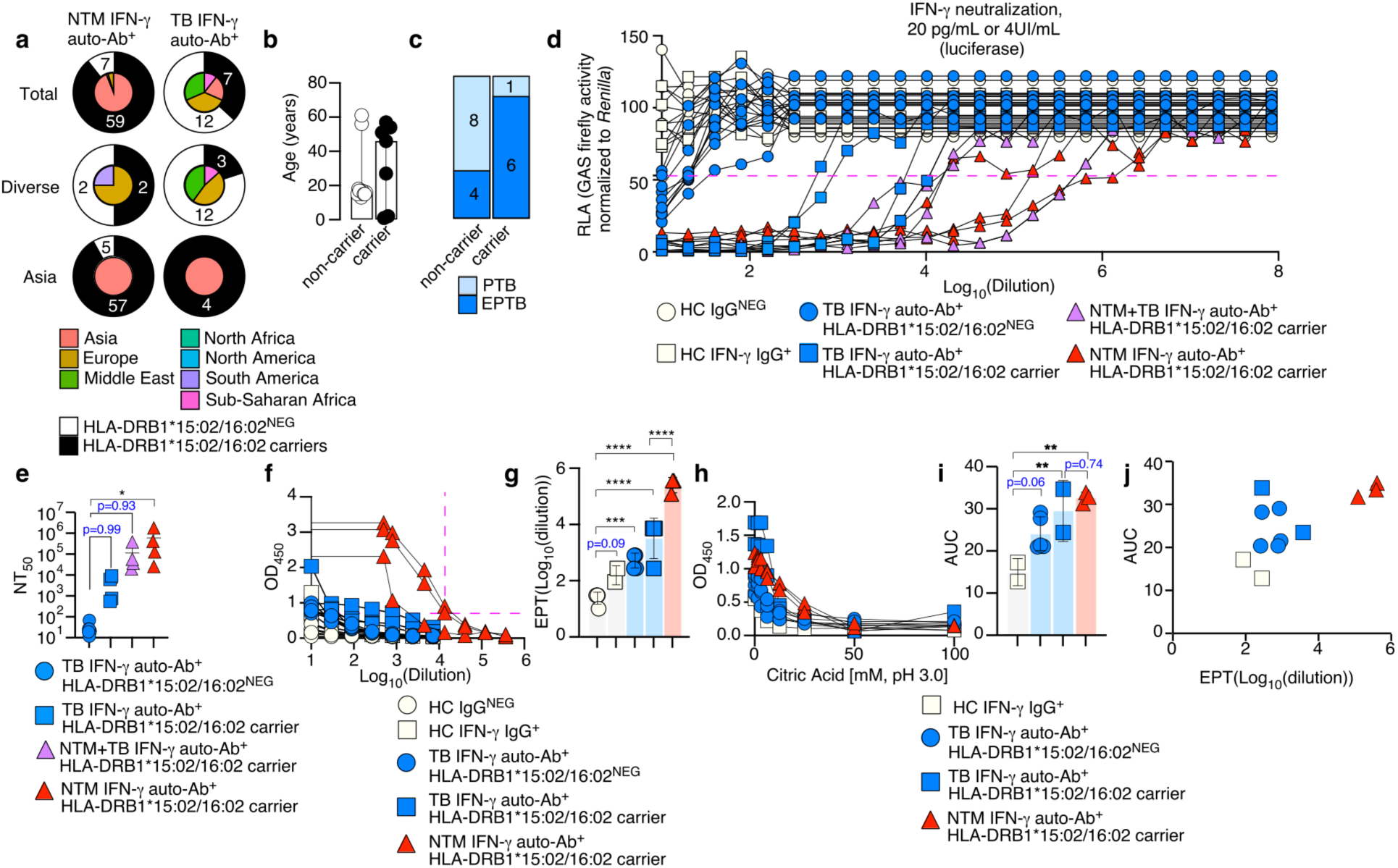
HLA-DRB1*15:02/16:02 alleles influence IFN-γ auto-Ab potency and disease severity by increased antibody abundance. **(A)** Inner parts of whole analysis denote ethnic distribution of individuals with neutralizing IFN-γ auto-Ab among NTM-infected (left) and TB (right) patients, segregated by total cohort, ethnically diverse individuals, and individuals of Asian descent. Outer parts of whole analysis denote HLA-DRB1*15:02/16:02 carriage (black) and non-carriers (white). **(B)** Age distribution of TB patients with (carrier) or without (non-carrier) HLA-DRB1*15:02/16:02 alleles. **(C)** Disease presentation (pulmonary TB [PTB] vs extrapulmonary TB [EPTB]) in HLA-DRB1*15:02/16:02 carrier vs non-carrier TB patients with neutralizing IFN-γ auto-Abs. **(D)** IFN-γ neutralization assay using a GAS-luciferase reporter system stimulated with 20 pg/mL or 4 UI/mL IFN-γ. Shown are serial plasma dilutions from healthy controls without (HC, white circles) or with detectable non-neutralizing IFN-γ auto-Abs (white squares), IFN-γR1 deficient patients (orange circles), TB HLA-DRB1*15:02/16:02 non-carriers (blue circles), TB HLA-DRB1*15:02/16:02 carriers (blue squares), NTM/TB-infected patients with IFN-γ auto-Abs (purple triangles) or NTM-infected patients with IFN-γ auto-Abs (red triangles). Dotted line indicates 53% RLA threshold for neutralization (pink). **(E)** Calculated neutralization titer (NT)₅₀ values from the Log_10_ normalized neutralization curves in (D). **(F)** Direct ELISA titer of total IFN-γ–binding IgG across groups healthy controls without (HC, white circles) or with detectable non-neutralizing IFN-γ auto-Abs (white squares), TB HLA-DRB1*15:02/16:02 non-carriers (blue circles), TB HLA-DRB1*15:02/16:02 carriers (blue squares) or NTM-infected (red triangles) patients with IFN-γ auto-Abs. Magenta dotted line indicates example endpoint titer. **(G)** Endpoint titer (EPT, Log₁₀) derived from ELISA in (F). **(H)** Citric acid elution assay to assess antibody avidity. Plotted is OD₄₅₀ following acid treatment (pH 3.0) with increasing citric acid concentrations [mM]. **(I)** Area under the curve (AUC) quantification from (H). **(J)** Correlation of EPT (x-axis) with avidity (AUC, y-axis) Statistical comparisons were performed using one-way ANOVA with Tukey’s correction for multiple comparisons. Adjusted *p* values are shown for key pairwise contrasts. All comparisons are corrected for multiple testing within the family. significance denoted as *p < 0.05, **p ≤ 0.01, ***p ≤ 0.001, ****p ≤ 0.0001, or left unmarked as comparison was not central to the interpretation.

**Table 4.** The association of HLA-DRB1* 15:02, HLA-DRB1*16:02, or HLA-DRB1* 15:02 and/or HLA-DRB1*16:02 alleles with neutralizing IFN-γ auto-Abs in Asia, North Africa, or the Middle East.

| ETHNIC | ALLELE | # CTL | # P | OR [95% CI] | P VALUE |
|---|---|---|---|---|---|
| ASIA | -- | 45 | 4 |  |  |
|  | DRB1*15:02 | 1 | 0 | 3.29 [0.02-72.57] | 0.5248 |
|  | DRB1*16:02 | 6 | 4 | 54.69[4.96-7583.99] | 0.0004 |
|  | DRB1*15:02 and/or DRB1*16:02 | 7 | 4 | 46.2 [4.26-6373.31] | 0.0007 |
| MIDDLE EAST | -- | 102 | 12 |  |  |
|  | DRB1*15:02 | 11 | 3 | 2.93 [0.66-10.96] | 0.1470 |
|  | DRB1*16:02 | 2 | 0 | 1.6 [0.01-21.31] | 0.7746 |
|  | DRB1*15:02 and/or DRB1*16:02 | 13 | 3 | 2.44 [0.55-8.93] | 0.2187 |
| NORTH AFRICA | -- | 144 | 2 |  |  |
|  | DRB1*15:02 | 14 | 0 | 1.79 [0.01-23.58] | 0.7257 |
|  | DRB1*16:02 | 2 | 0 | 11.39 [0.08-206.63] | 0.2421 |
|  | DRB1*15:02 and/or DRB1*16:02 | 16 | 0 | 1.55 [0.01-20.26] | 0.7879 |

*OR for DRB1\*15:02, DRB1\*16:02, or DRB1\*15:02 and/or DRB1\*16:02 alleles, with adjustment for ethnicity by Firth’s bias-corrected logistic regression. Firth’s correction can be used to estimate non-zero ORs and finite CIs despite the absence of DRB1\*15:02 or DRB1\*16:02 carriers for some ethnic populations.*

### HLA-DRB1*15:02/16:02 underlie IFN-γ auto-Ab potency in a quantitative model of antimycobacterial immunity

Given that the penetrance and severity of mycobacterial disease inversely correlate with IFN-γ activity - highlighting IFN-γ–dependent immunity as a quantitative determinant of anti-mycobacterial defense - we then hypothesized that HLA-DRB1*15:02/16:02 may enhance the potency of IFN-γ auto-Abs. IFN-γ auto-Abs from HLA-DRB1*15:02/16:02 carriers, particularly in NTM-infected patients, had a neutralization titer (NT)₅₀ values nearly three orders of magnitude higher than those in TB patients, indicating much greater neutralizing potency and reflecting the ∼1,000-fold lower virulence of NTM relative to Mtb (Fig. 5D-E, SFig. 5A). In line with this, NTM-infected patients with IFN-γ auto-Abs can neutralize 100-1000-fold more IFN-γ when compared to TB patients with these auto-Abs (SFig. 5B-C). To investigate a mechanism by which these auto-Abs achieve potent neutralization, we first assessed their binding titers by ELISA. IFN-γ IgG auto-Abs from HLA-DRB1*15:02/16:02 carriers - especially in NTM-infected patients - exhibited significantly higher endpoint titers when compared to TB patients and healthy controls (Fig. 5F-G), suggesting enhanced potency may be driven, at least in part, by increased antibody abundance. Next, to qualitatively assess the avidity of these auto-Abs, we normalized for antibody abundance by appropriately diluting the samples to comparable OD levels, followed by weak acid elution to disrupt low-avidity interactions. We then measured the remaining IFN-γ–bound antibody to estimate relative avidity across groups. Auto-Abs from HLA-DRB1*15:02/16:02 carriers - particularly those from NTM-infected patients - exhibited greater acid resistance as determined by higher area under the curve (AUC) values compared to non-carriers (Fig. 5H–I), consistent with increased avidity. However, no significant difference in avidity was observed between carriers with NTM infections versus TB, suggesting that the more severe disease phenotype in NTM infections may be driven less by antibody avidity and more by differences in antibody abundance (Fig. 5J). Collectively, these findings suggest that HLA-DRB1*15:02/*16:02 carriage amplifies IFN-γ auto-Ab potency primarily through increased antibody abundance, and thereby aggravating clinical consequences, in terms of severity and age of onset of TB, which reinforces a quantitative model in which graded reductions in IFN-γ activity shape the clinical spectrum of TB through NTM disease.

### HLA-DRB1*15:02/16:02 confer a predisposition to durably neutralizing IFN-γ auto-Abs

Robust, high-potency antibody responses arise from affinity maturation and durable plasma cell output; accordingly, the resistance of some patients with severe, recurrent NTM infections to anti-CD20 mAb-mediated B cell–depletion therapy suggests persistence of long-lived humoral immunity in the form of CD20^-/lo^ plasma cells producing IFN-γ auto-Abs(*25, 57, 58*). We therefore evaluated whether IFN-γ auto-Abs represent stable humoral responses in patients with or without the HLA-DRB1*15:02*/*16:02 class II alleles with TB relative to those with NTM infections. To this end, we analyzed longitudinal samples collected up to 156 months after diagnosis. In two TB patients lacking these alleles, IFN-γ auto-Abs were transient - detectable earlier in life but subsequently declining to undetectable levels by both ELISA and neutralization at 156 months of follow-up (SFig. 5D–E). In contrast, four TB patients carrying HLA-DRB1*15:02/*16:02 exhibited persistent neutralizing IFN-γ auto-Abs that remained detectable up to 84 months of follow-up (SFig. 5D–E). Similarly, four NTM-infected patients displayed sustained, high-potency neutralizing IFN-γ auto-Abs, consistent with prior reports(*24*). Notably, in one NTM-infected patient, IFN-γ auto-Abs were detectable prior to any clinical indication of mycobacterial disease, suggesting that these auto-Abs can develop prior to infection and, once established, persist durably (SFig. 5D–E). Altogether, these findings suggest that the strong enrichment of HLA-DRB1*15:02 and *16:02 among patients of Asian descent with mycobacterial disease - whether NTM infections or TB - reflects a genetic predisposition to the development of neutralizing IFN-γ auto-Abs. These alleles appear to confer vulnerability to more severe disease through elevated antibody abundance rather than increased avidity. In contrast, young non-carriers may develop neutralizing IFN-γ auto-Abs through distinct, HLA-independent mechanisms, resulting in less potent auto-Abs and consequently milder disease phenotypes. Furthermore, HLA-DRB1*15:02/16:02 class II alleles not only predispose to the generation of neutralizing IFN-γ auto-Abs but also determine a durable humoral response whose magnitude and persistence confer a lifelong susceptibility to, and severity of, extrapulmonary TB and/or NTM disease.

## Discussion

We report autoimmune disruption of IFN-γ immunity as a novel etiology of TB. Auto-Abs against IFN-γ were first described more than two decades ago in a patient who developed disseminated NTM infection, notably preceded by TB one year earlier, suggesting these auto-Abs may have already contributed to susceptibility to TB (*20*). Since then, >600 cases of neutralizing IFN-γ auto-Abs have been reported, almost exclusively in adults of East or Southeast Asian ancestry carrying HLA-DRB1*15:02 or *16:02 class II alleles, in whom these auto-Abs underlie NTM disease, with no reported cases of isolated TB (*21, 24, 26*). In this study, we underscore the importance of an antigen-agnostic, function-first screen - beginning with assessment of neutralization of IFN-γ activity by plasma or serum from patients with unexplained TB. This approach enabled identification of weakly or moderately neutralizing IFN-γ auto-Abs, as well as antagonistic IFN-γR2 auto-Abs. Autoimmune disruption of IFN-γ immunity in patients with TB cannot be detected with the standard detection-first approaches used by clinical laboratories, as these methods have been optimized to detect highly neutralizing IFN-γ auto-Abs underlying infections with NTM centered on the cytokine, IFN-γ, but not its receptor (*21*). By documenting two autoimmune phenocopies of relatively mild inborn errors of IFN-γ immunity as causes of TB, we expand the spectrum of auto-Abs underlying mycobacterial disease and redefine the clinical and epidemiological model historically associated with such pathogenic auto-Abs.

Our data define three categories of patients distinguished by auto-Ab specificity, potency, age, ancestry, and clinical presentation that diverge from the immunological, clinical, and epidemiological paradigm. The first category comprises pediatric and adolescent patients with neutralizing IFN-γ auto-Abs lacking HLA association and manifesting predominantly as pulmonary TB; their auto-Abs are weaker and less durable, suggesting that modest IFN-γ neutralization underlies TB but below the threshold driving disseminated NTM disease. The second category includes pediatric and adolescent patients with antagonistic IFN-γR2 auto-Abs that display an expansion of “age-associated” DN2 B cells and broader autoreactivities consistent with a mechanistically distinct break in tolerance (*59–62*). The third category are adults with IFN-γ auto-Abs who more closely resemble the classical profile in ancestry, HLA-DRB1*15:02/*16:02 restriction, and antibody potency, and currently present with extrapulmonary TB though notably without established NTM disease, extending the clinical and immunological continuum of IFN-γ autoimmunity. The first two categories of patients generally recover fully with standard protocols, whereas the third category may benefit from closer monitoring to prevent progression to more severe NTM infections. Despite this heterogeneity, all groups converge on impaired IFN-γ responsiveness with otherwise intact anti-mycobacterial immunity, phenocopying relatively mild inborn errors of IFN-γ immunity through acquired autoimmunity.

These observations raise the question of the underlying etiology of the auto-Abs themselves. In childhood and adolescent cases with auto-Abs against IFN-γ or IFN-γR2, we identified no HLA association. The diversity of HLA-class II alleles at the three classical loci - DR, DQ, DP - seemed to be similar to that of randomly selected healthy individuals of the general population with no detectable neutralizing IFN-γ auto-Abs. Together with their early onset and broader autoreactivies-overlapping with those observed in patients with X-linked recessive FOXP3 deficiency, a condition characterized by impaired Treg function, this suggests predisposing defects in central or peripheral immune tolerance. By contrast, the HLA-DRB1*15:02 or *16:02-restricted adult phenotype points to a distinct, antigen-driven mechanism shaped by genetic background and environmental exposure with autoreactivies overlapping with AIRE- and FOXP3-deficient patients. Collectively, these findings support the existence of genetic determinism governing the emergence of these pathogenic auto-Abs, warranting further investigation into their single-gene lesions to define novel mechanisms of breaches of immune tolerance.

The parallel with the single-gene lesions underlying mycobacterial diseases is striking. Whereas MSMD is a consequence of rare IEI that severely compromise responses to or production of IFN-γ, more subtle inherited defects can underlie isolated TB. Age of onset, penetrance, and outcome of MSMD are all defined by the nature of the genetic etiologies and severity of the IFN-γ deficit. We proposed as early as 2000 that IFN-γ immunity is a quantitative trait governing anti-mycobacterial host defense (*18*). To date, only three monogenic defects— homozygosity for the common TYK2 P1104A allele, or complete deficiency of TNF or LY9 (*38, 39, 63, 64*) - have been shown to only underlie isolated PTB in otherwise healthy individuals, whereas mutations in *IL12RB1*, *PDCD1*, and *ITK* lead to broader phenotypes including TB (*65–67*). We define an autoimmune disruption of IFN-γ immunity where weakly neutralizing auto-Abs targeting IFN-γ or IFN-γR2 predispose to PTB in the young, while more potent neutralizing IFN-γ auto-Abs underlie EPTB in adults, yet without susceptibility to infections with NTM. Both single-gene lesions and auto-Ab influence IFN-γ immunity in a quantitative manner, with profound defects underlying BCG or NTM disease, while more subtle defects can underlie TB, consistent with Mtb being approximately 1,000-fold more virulent than BCG and NTM.

Our study provides an example of cytokine auto-Abs underlying a small but significant proportion of patients with a common infectious disease. Neutralizing auto-Abs against type I IFNs account for an unprecedented fraction of cases across a growing number of severe viral diseases (*68*), as exemplified by lethal COVID-19 pneumonia (20% of cases) and West Nile virus encephalitis (40% of cases) (*69–73*). Auto-Abs disrupting IFN-γ do not explain such a high proportion of TB cases, probably reflecting their lower prevalence in the general population. Nevertheless, they underlie more cases than previously appreciated, extending prior observations in NTM disease and paralleling reports of neutralizing auto-Abs to IL-6 (*74–76*), IL-17A/F (*74, 77*), IL-27 (*78*), and GM-CSF (*79–82*) underlying severe staphylococcal infections, chronic mucocutaneous candidiasis (CMC), Epstein-Barr virus (EBV), cryptococcosis or nocardiosis respectively. Our findings are also reminiscent of the recent observation that approximately 3.5% of patients with inflammatory bowel disease (IBD) are driven by auto-Abs neutralizing IL-10, particularly in individuals carrying the associated HLA risk alleles for IBD (*83*). Altogether, these studies support the view that both infectious and inflammatory diseases should be considered through the dual lens of monogenic lesions and their autoimmune phenocopies.

### Limitations of the study

An important limitation of this study is that, although patients were assembled from multiple independent cohorts or collections of patients, the prevalence estimates and overall contribution of IFN-γ/IFN-γR2 auto-Abs to TB have not yet been validated in an independent replication cohort. Moreover, the prevalence of extrapulmonary TB among adults in the cohorts studied here was lower than that reported in some other well-characterized TB cohorts, limiting our ability to determine the contribution of these auto-Abs to extrapulmonary disease beyond childhood (*84*).

Accordingly, these estimates should be interpreted as those observed in the cohorts analyzed here. Future studies in additional geographically and ethnically diverse populations, including cohorts with greater representation of extrapulmonary TB, will be important to refine these estimates and determine their generalizability.

## Methods

### Human subjects

Studies involving patients and healthy volunteers were approved by the relevant institutional review boards and ethics committees in accordance with the Declaration of Helsinki and local regulations. Experiments were conducted in the USA and France with IRB approval from The Rockefeller University (protocol JCA-0699) and the Imagine Institute. Written informed consent was obtained from all participants. Healthy controls were locally recruited at The Rockefeller University (protocol JCA-0709) and the Imagine Institute or accessed through collaboration with the Etablissement du Sang study group. The patients enrolled were diagnosed with TB, based on a combination of clinical signs. Evidence of Mtb infection documented by chest X rays and computed tomography (CT) demonstrating nodular lesions consistent with isolated or concurrent PTB. Histological analysis of affected tissues detailing granulomas and detected acid-fast bacteria by Ziehl–Neelsen staining. Cultures of sputum, bronchoalveolar lavage fluid and/or tissue samples that were positive for Mtb. For diagnosis of EPTB, patients had to present with definitive evidence of clinical signs beyond the lung with or without PTB. Immunological diagnosis such as Quantiferon was also performed for some patients. Any patient with known genetic etiology underlying mycobacterial disease were excluded from the study. All samples were collected between 2009 and 2023. Colombian and Moroccan cohorts have been previously described (*41*)

### Screening of auto-Abs to IFN-γ by luciferase assay

Luciferase assays measuring IFN-γ activity were performed as previously described(*31*). Briefly, *IFNAR1*⁻/⁻ HeLa cells were co-transfected with two plasmids: one encoding firefly luciferase under the control of six tandem repeats of the human GAS promoter, and a second plasmid constitutively expressing Renilla luciferase for normalization (Qiagen Cignal reporter assay kit, CCS-009L). Transfection was carried out using Lipofectamine LTX and Plus reagent (Invitrogen, 15338-100) for 24 hours. After transfection, cells were cultured in DMEM (Thermo Fisher Scientific) supplemented with 5% FBS and 10% serum or plasma from either healthy controls or patients (heat-inactivated at 56°C for 20 minutes). Cells were then stimulated with 20 pg/mL or 4 UI/mL of recombinant IFN-γ (Imukin) for 16 hours at 37°C. Following stimulation, cells were lysed for 10 minutes at room temperature, and luciferase activity was measured using the Dual-Glo Luciferase Assay System (Promega, E2940) according to the manufacturer’s instructions. Luminescence was detected with a SpectraMax Id3 plate reader (Molecular Devices). Firefly luciferase activity was normalized to Renilla luciferase activity for each well. These values were then further normalized to the fold induction observed with healthy control of the general population or contact control serum stimulated with 20 pg/mL or 4 UI/mL IFN-γ, relative to the same serum under non-stimulated conditions. Samples were classified as neutralizing if the IFN-γ–induced firefly luciferase activity (normalized to Renilla) was reduced to <53% of the mean induction observed in healthy controls tested on the same day. The neutralization threshold was defined based on the observation that individuals from the general population did not reproducibly fall below this level.

### Screening of auto-Abs to IL-12 by luciferase assay

IL-12-neutralizing activity was assessed using the IL-12 Bioassay (Promega), consisting of human cells expressing the IL-12 receptor and an IL-12-responsive luciferase reporter. Cells (4 × 10⁴/well) were plated in 50 µL in 96-well plates and incubated for 18–22 h at 37°C and 5% CO₂. Cells were then treated with IL-12 (R&D Systems; 10 ng/mL final concentration) and 10 µL patient serum for 5.5 h. Ustekinumab (MedChem Express; HY-P9909-1mg; 100 µg/mL) served as a positive blocking control. Luminescence was measured using Bio-Glo™ Luciferase Assay System on a VICTOR® Nivo™ system (400–750 nm) according to the manufacturer’s protocol. Values were normalized to the median induction of non-neutralizing controls tested on the same day and expressed as a percentage. Samples with <50% of the control median response were considered neutralizing.

### Screening of auto-Abs to IL-23 by SEAP reporter

IL-23-neutralizing activity was assessed using HEK-Blue IL-23 cells (InvivoGen, hkb-il23), which express the human IL-23 receptor complex, STAT3, and a STAT3-inducible secreted embryonic alkaline phosphatase (SEAP) reporter. Cells were suspended at ∼5.6 × 10⁵ cells/mL, and ∼5 × 10⁴ cells/well were incubated with recombinant human IL-23 (R&D Systems; 1 ng/mL final concentration) and 10 µL patient serum in 96-well plates. Guselkumab (10 µg/mL) served as a positive blocking control. Following overnight incubation at 37°C and 5% CO₂, 20 µL supernatant was transferred to 180 µL QUANTI-Blue™ Solution and incubated for 1 h at 37°C. SEAP activity was measured at 620–655 nm using a SpectraMax iD+ plate reader (Molecular Devices). Values were normalized to the median induction of non-neutralizing controls tested on the same day and expressed as a percentage. Samples with <50% of the control median response were considered neutralizing.

### Screening of auto-Abs to GM-CSF by pSTAT5 intracellular staining

Human PBMCs from healthy controls were isolated by Ficoll-Hypaque density centrifugation (Merck). Monocytes were enriched by magnetic-activated cell sorting (MACS) using CD14^+^ positive selection (Miltenyi Biotec, 130-117-337). Monocytes were plated at 1 × 10^5^/well in 96-well V-bottom plates in 100 µL RPMI containing 10% patient or control plasma. Monocytes were left unstimulated or stimulated with rhGM-CSF (20 ng/mL; R&D Systems) or rhIL-3 (100 ng/mL; Miltenyi Biotec) for 30 min at 37°C. Cells were stained with Aqua Dead Cell Stain, a viability dye (Thermo Fisher Scientific), then fixed and permeabilized (eBioscience). The permeabilized cells were then stained with PE-conjugated anti-p-STAT5 (pY694; BD Biosciences) overnight (OT) at 4°C. Data were acquired on a Agilent Novocyte (Agilent Technologies) and analyzed using FlowJo v10.6.2.

### Screening of auto-Abs to TNF by SEAP reporter

TNF-neutralizing activity was assessed using HEK-Blue TNF-α cells (InvivoGen, hkb-tnfdmyd), which express human TNFR1/TNFR2 and an NF-κB/AP-1-inducible secreted embryonic alkaline phosphatase (SEAP) reporter. Cells were incubated with recombinant human TNF and 10% patient or control plasma; plasma from TB patients receiving anti-TNF therapy served as a positive blocking control. Following overnight incubation at 37°C and 5% CO₂, supernatants were transferred to QUANTI-Blue Solution and incubated for 1 h at 37°C. SEAP activity was measured at 620–655 nm. Values were normalized to the median induction of non-neutralizing controls tested on the same day and expressed as a percentage. Samples with <50% of the control median response were considered neutralizing.

### IgG purification and assessment of IFN-γ neutralization via pSTAT1 induction

IgG antibodies were purified from plasma or serum using NAb Protein G Spin Columns (Thermo Fisher Scientific, 89953). Briefly, 100–200 μL of plasma or serum was mixed with 300–400 μL of Pierce Protein G IgG Binding Buffer (Thermo Fisher Scientific, 21019) and applied to the column. After binding, the columns were washed four times with 400 μL of phosphate-buffered saline (PBS), and bound IgG was eluted with 400 μL of 0.1 M glycine (pH 2.7). Eluates were immediately neutralized with 40 μL of 1.5 M Tris buffer (pH 8.0). Purified IgG was then concentrated and buffer-exchanged into PBS using Pierce Protein Concentrators PES, 100K MWCO (#88524). Protein concentrations of both IgG-enriched and IgG-depleted fractions were measured using a NanoDrop 2000 spectrophotometer (Thermo Fisher Scientific). To evaluate the neutralizing activity of purified or IgG-depleted fractions, THP-1 cells were stimulated with 20 pg/mL IFN-γ in the presence of each fraction for 15–20 minutes. Following stimulation, cells were washed with PBS and stained with a live/dead viability dye (BioLegend, 423106). Cells were then washed in PBS containing 2% FCS and fixed with BD Fixation Buffer (BD Biosciences, 554655) for 10 minutes at 37°C. After an additional PBS–2% FCS wash, cells were permeabilized using Perm Buffer III (BD Biosciences, 558052) for 20 minutes at room temperature. Permeabilized cells were stained with PE-conjugated anti-pSTAT1(BD Biosciences, 612133) for 2–3 hours at room temperature. Cells were washed again, and events were acquired by flow cytometry on the LSR-II or the Attune.

### Generation of knockout and overexpression THP-1 cell lines

To knockout *IFNGR2* in THP-1 cells, guide RNAs (gRNAs) were synthesized by Synthego, 5’-GGAGCGGGCAGCUGGGAAAG-3’, 5’-GGUCCUGAGUUGGGAGCCAG-3’, 5’-CUUACUAUUUAAACUGCACU-3’. They were combined with recombinant cas9 protein to form a complex used for the nucleofection of THP-1 cells, in accordance with the manufacturer’s instructions. For overexpression studies in THP-1 cells, stable lentivirus-mediated transduction with WT IFNGR2 cDNAs for were inserted into a modified pSCRPSY vector (KT368137.1) with a PaqCI cutting site expressing blue fluorescent protein (RFP). The PaqCI site was used for cDNA insertion with InFusion. We checked the entire sequences of the *IFNGR2* cDNAs in the plasmids by Plasmidsaurus. Knockout and overexpression THP-1 cell lines were validated by surface staining with IFN-γR2 antibody (R&D Systems, FAB773A).

### Validation of IFN-γR2 IgG auto-Abs

To validate the specificity of the IFN-γR2 IgG auto-Abs, wild-type (WT), IFN-γR1 deficient, IFN-γR2 deficient, or IFN-γR2–overexpressing THP-1 cells were used. All cells were pretreated with Fc receptor blocking reagent (Miltenyi Biotec, 130-059-901) and incubated with plasma or serum from one of the following sources: (i) a TB patient with circulating IFN-γR2–specific IgG auto-Abs, (ii) NTM-infected patients with IFN-γ–specific IgG auto-Abs, or (iii) healthy controls.

To detect membrane-bound IgG, cells were subsequently stained with an APC-conjugated anti-human IgG secondary antibody (Jackson ImmunoResearch, 109-005-008) and analyzed by flow cytometry.

### Screening of auto-Abs to IFN-γ, IFN-γR1, and IFN-γR2 by ELISA and avidity assay

96–well ELISA plates (MaxiSorp, Thermo Fisher Scientific) were coated overnight at 4°C with 5 μg/mL of recombinant IFN-γ (Imukin), IFN-γR1 (Sino Biological, 10338-H08H-1), or IFN-γR2 (LSBio, LS-G96850-100). Plates were washed with PBS containing 0.01% Tween 20 and then blocked with 10% BSA overnight at 4°C. After blocking, plates were washed again and incubated with 1:25 diluted plasma from patients or healthy controls for at least 12 hours at 4°C. Following incubation, plates were thoroughly washed and probed with an HRP-conjugated, Fc-specific goat anti-human IgG antibody (1:10,000; Jackson ImmunoResearch, 109-035-008) for 2 hours at room temperature. Plates were then washed, substrate was added, and optical density (OD) was measured. To assess autoantibody avidity, a standard ELISA was performed with an additional elution step using 0.5 M citric acid (pH 3.0) for 15 minutes following plasma incubation. To ensure accurate comparison of avidity across samples, all plasma samples were pre-titrated and diluted to normalize for total antigen-specific antibody content.

### Cytokine and antibody quantification in plasma or serum samples

Cytokines (IL-1β, IL-6, TNF, IP-10) were measured in plasma or serum using the LEGENDplex Human Anti-Virus Response Panel 1 (13-plex; BioLegend, 741270) as previously described(*85*). Immunoglobulin isotypes were quantified with the LEGENDplex Human Ig Isotyping Panel (6-plex; BioLegend, 740640), following the manufacturer’s instructions.

### Analysis of CD4^+^ T cell responses to Mtb or cellular responses to BCG

PBMCs (3 × 10⁵ cells) were dispensed into U-bottom 96-well plates in 200 μL of complete medium and either left unstimulated or stimulated with heat-killed *Mycobacterium tuberculosis* (HKMTb; InVivoGen, Cat. tlrl-hkmt-5, 50 μg/mL) for 72 h or *Mycobacterium bovis* BCG for 24–48 h at 37 °C. Following stimulation, cells were stained for intracellular cytokines and acquired on an Aurora 1232 cytometer (Cytek), as previously described(*67*).

### Plasma-mediated block of IFN-γ-dependent control of *M. abscessus* infection in THP-1 cells

THP-1 cells were seeded, and activated with 20 ng/mL of PMA, in 96-well plates and allowed to rest for 24 h before assay initiation. Plasma samples from TB or NTM-infected patients carrying IFN-γ or IFN-γR2 auto-Abs were incubated with 10IU recombinant human IFN-γ (Imukin) for 1 h and then added to the cells. After 24 h of exposure to plasma, cells were infected with mScarlet-expressing *Mycobacterium abscessus*. Infection was monitored by real-time fluorescence imaging, and mScarlet signal was quantified longitudinally as a proxy for bacterial growth. Infection was quantified over 40 hours at 2-hour intervals as the frequency of infected cells. IFN-γ–mediated protection was calculated at each time point as the difference in infection frequency between unstimulated and IFN-γ–stimulated conditions (Δ infection frequency, non-stimulated − +IFN-γ).

### *In vitro* B cell stimulations

Peripheral blood mononuclear cells (PBMCs) from healthy donors and patients were plated at 200,000 cells per well in U-bottom 96-well plates in RPMI supplemented with 10% FBS, 1× non-essential amino acids (Gibco, 11140050), and 5 μg/mL insulin (Santa Cruz Biotechnology, sc-29062). Cells were stimulated for 7 days under either T-independent or T-dependent conditions. For T-independent stimulation, cells were treated with 1 μg/mL class B CpG ODN 2006 (InvivoGen, TLRL-2006-1) in combination with IL-21 (50 ng/mL; PeproTech, 200-21), IFN-γ (Imukin), and IL-2 (50 ng/mL; PeproTech, 200-02). For T-dependent stimulation, cells were treated with Mega CD40 ligand (0.2 μg/mL; Enzo Life Sciences, ALX-522-110-C010) together with IL-21 (50 ng/mL; PeproTech, 200-21) and IL-2 (50 ng/mL; PeproTech, 200-02).

### Deep immunophenotyping of PBMCs

Deep immunophenotyping was performed on freshly thawed peripheral blood mononuclear cells (PBMCs), as previously described(*13*), with minor modifications. Briefly, 1.0–1.5 × 10⁶ cells were stained with LIVE/DEAD Fixable Blue (Invitrogen, L34962) and incubated with Fc receptor (FcR) Blocking Reagent (Miltenyi Biotec, 130-059-901) on ice for 15 minutes. Cells were then washed and surface-stained with a multicolor panel comprising over 40 markers (see Supplementary Table 5 for full antibody list, clones, fluorochromes, and dilutions), including lineage, activation, differentiation, and chemokine receptors. Staining was performed in Brilliant Stain Buffer Plus (BD Biosciences, 566385) on ice for 30 minutes and then washed. Subsequently, streptavidin-conjugated PE-Cy5 reagent (BioLegend, 405205) was added for 20 minutes. After final washes, cells were fixed in 1% paraformaldehyde (PFA) in PBS and acquired using a Cytek Aurora full-spectrum cytometer. Data were analyzed by manual gating in FlowJo (v10.8.1)

### B cell immunophenotyping of PBMCs

B cell immunophenotyping was performed on freshly thawed PBMCs, as previously described(*86*). For all experiments, 1–2 × 10⁶ PBMCs were stained with Zombie NIR viability dye (BioLegend, 423106). Surface staining was performed on ice using a multicolor antibody panel targeting B cell lineage and activation markers (full antibody list in Supplementary Table 6). Staining was performed in Brilliant Stain Buffer Plus (BD Biosciences, 566385). Following surface staining, cells were fixed and permeabilized using the FOXP3 transcription factor staining buffer set (eBioscience, 00-5523-00) and incubated overnight with anti–T-bet–PE/Cy7 (BioLegend, 644823) for intracellular detection. Samples were acquired on a Cytek Aurora full-spectrum flow cytometer and analyzed using FlowJo (v10.8.1) and visualized using R (v4.3.3).

### scRNA-seq

Single-cell RNA sequencing (scRNA-seq) was performed on cryopreserved PBMCs. Cells were filtered through 70-μm (Miltenyi Biotec, 130-098-462) and 40-μm (Corning, 352340) strainers, washed in PBS + 0.5% FBS, and processed for single-cell capture using the 10X Genomics Chromium platform. Libraries were prepared with the Chromium Single Cell 3′ Reagent Kit (v3 Chemistry) and sequenced on an Illumina NovaSeq 6000. Data were processed with CellRanger, with ∼10,000 cells sequenced per sample. For baseline analysis, new data were integrated with previously published healthy control data (*13*). Quality control performed by manually inspecting the percentage of mitochondrial genes, the number of mRNA molecules, and the number of detected genes per cell, followed by application of quality control cut-offs. Batch correction were performed using Harmony relative to a reference PBMC dataset (*87*). To annotate cell types in our dataset, we used an anchor-based label transfer strategy with Seurat (*88*). Anchors were identified between the Harmony-integrated reference and the query dataset (processed with PCA), enabling label transfer and projection of query cells into the reference UMAP space. UMAP was used for visualization. Public 10X datasets were excluded from downstream analyses. Gene expression was quantified using Seurat(*88*). Pseudobulk profiles were generated by summing reads per cluster (*89*). PCA was performed on variance-stabilized counts with batch correction via removeBatchEffect (limma) (*90*).Differential expression was assessed with DESeq2 (*91*). GSEA was conducted with fgsea against MSigDB gene sets, as well as a custom gene set of shared HKMTb- and IFN-γ–responsive genes. Genes were ranked by the DESeq2 Wald statistic, which incorporates both effect size and its standard error, providing a stable ranking metric robust to low-count genes (*92*). To construct the custom gene set, DEGs were independently identified in Classical Monocytes from two pseudobulk DESeq2 comparisons: IFN-γ–stimulated versus unstimulated and HKMTb-stimulated versus control conditions. Significant DEGs were defined by adjusted p-value < 0.05 and |log₂ fold change| > 1.5, and the intersection across both comparisons was taken to represent a shared transcriptional response to IFN-γ and HKMTb stimulation.

### Autoantibody profiling and analysis (HuProt arrays)

Protein microarrays (HuProt, CDI Laboratories) were performed as previously described(*31, 56*). Briefly, the protein microarrays were blocked for 90 min at room temperature in PBS containing 2% BSA and 0.05% Tween-20 (blocking buffer), followed by overnight incubation with patient or donor serum diluted 1:2,000 in blocking buffer. Arrays underwent five 5-min washes in PBS-T (PBS with 0.05% Tween-20), followed by incubation with Alexa Fluor 647 goat anti-human IgG (1:2,000; Thermo Fisher Scientific, A-21445, RRID: AB_2535862) and Dylight 550 goat anti-GST (1:10,000; Columbia Biosciences, D9-1310) diluted in blocking buffer for 90 min, protected from light. Following five additional PBS-T washes, arrays were briefly rinsed three times with deionized water, dried by centrifugation, and scanned the same day using an Innoscan 1100AL fluorescence scanner (Innopsys) and Mapix v.9.1.0 software. Signal intensities were extracted and background-corrected using GenePix Pro software (v.5.1.0.19 and v.7), and data were normalized across experiments to control for batch variation. Additional healthy donor data generated using an identical protocol were included in the analysis. HuProt protein array data were preprocessed by setting negative values to zero, averaging technical replicates, and log₂-transforming the data after flooring low values. Batch effects arising from independently processed datasets—including AIRE-deficient patient samples acquired separately and publicly available FOXP3-deficient patient data—were corrected using the removeBatchEffect function from the limma package (*37, 52*). Differential autoantibody binding was determined using limma, with group-specific comparisons defined by a contrast matrix relative to healthy controls. To define significant and biologically meaningful autoreactivities, autoantibody targets were identified by applying an adjusted *P* value threshold of <0.01. In addition, protein positivity in each sample was defined relative to the healthy control distribution, with signals exceeding the 97th percentile of healthy controls considered positive. To account for unequal cohort sizes, we applied a prevalence-based filter requiring that a protein be positive in a minimum fraction of individuals within each group before being retained. Group-associated autoantigens were defined as proteins meeting both differential-reactivity and prevalence criteria. Principal component analysis (PCA) was performed on the set of significant targets shared across patient groups using scaled and centered data. Statistical analyses and PCA visualizations were performed using R (v4.3.3).

### Whole exome sequencing and HLA imputation

Whole-exome sequencing (WES) was performed at the Imagine Institute Genomics Core. Exonic regions were enriched using the SureSelectXT Library Prep Kit (Agilent Technologies) and sequenced on an Illumina platform with paired end reads. Raw data were processed with the Illumina DRAGEN germline pipeline v4.0.3 for alignment to hg38 and variant calling(*93*). HLA alleles for HLA-A, -B, -C, -DPB1, -DQA1, -DQB1, and -DRB1 were imputed using(*94*).

### Statistical analysis

One-way analysis of variance (ANOVA) or Multiple Comparisons were used in the corresponding datasets to investigate statistical difference as specified. Firth’s logistic regression was used to determine odds ratios (OR), 95% confidence intervals, and significance where noted. Bar graphs throughout the figures represent either the mean and the standard deviations. *P* values of 0.05 and below are statistically significant. \**p*< 0.05, \*\**p*< 0.01, \*\*\**p*< 0.001, and \*\*\*\**p*< 0.0001, and ns indicates not significant (or not marked) or not relevant analysis for the interpretation where marked.

## Acknowledgements

We thank all patients and their families for their participation in this study. We are grateful to all members of the HGID laboratory for helpful discussions and to the National Facility for Autoimmunity and Serology Profiling at SciLifeLab for instrumental support. We thank Pascal Chavanet for his contributions and collaboration. We also acknowledge the members of the CONSTANCES Cohort, the 3C-Dijon Study, and the Etablissement du Sang study group (see Supplementary Acknowledgments for consortium details). We thank Lazaro Lorenzo, Maya Chrabieh, Abigail Bejou, Mark Woollett, Kerel Francis, Dana Liu, and Yelena Nemirovskaya for their administrative assistance. J.P. thanks Beasley for companionship during the preparation of this work.

## Funding

This work was supported by the Howard Hughes Medical Institute, The Rockefeller University, the St. Giles Foundation, the NIH (R01AI095983 and U19AI162568), the National Center for Advancing Translational Sciences (NCATS), and the NIH Clinical and Translational Science Award (CTSA) program (UL1TR001866). Additional support was provided by the French National Research Agency (ANR) under the France 2030 program (ANR-10-IAHU-01), the Integrative Biology of Emerging Infectious Disease Laboratory of Excellence (ANR-10-LABX-62-IBEID), the GENMSMD (ANR-16-CE17-0005-01), MAFMACRO (ANR-22-CE92-0008), and AI2D (ANR-22-CE15-0046) projects, the French Foundation for Medical Research (FRM) (EQU202503020018), ANRS (ECTZ170784-ANRS0073), the Square Foundation for Science, William E. Ford, Gabriel Caillaux, and the General Atlantic Foundation. This work was also partly supported by the Swiss National Science Foundation (Grant CRSII5_213514). Additional institutional support was provided by INSERM (poste d’accueil). NYC TRAC Developmental Project Award through National Institute of Allergy and Infectious Diseases (NIAID) grant P30AI168433.

## Individual support includes

JNP, funded by the Stony Wold-Herbert Fund, Inc.

EF, supported by the FRM PhD program (FDM202406018939), Institut Servier, CMIT, ESCMID, and RICAI.

AG, supported by a fellowship from ANR-10-LABX-62-01.

AY, supported by the CRI/Carson Family Foundation (CRI5801), EADV, the Swiss National Science Foundation (Postdoc.Mobility), and the Thrasher Research Fund.

DL, supported by the FRM for medical residents and fellows, and an ESID bridge grant. PB, RL, and TLV, supported by the Bettencourt-Schueller Foundation Program.

A. Behere, AC, and NL, supported by the Swedish Research Council and the Göran Gustafsson Foundation.

SGT, supported by an Investigator Grant awarded by the National Health and Medical Research Council of Australia (1176665).

C-.L.K., supported by the National Science and Technology Council (NSTC112-2923-B-182-001-MY4) and Chang Gung Memorial Hospital (CMRPD1N0201 and BMRPB98).

## Author contributions

Conceptualization: J.N.P., S.B.-D., C.-L.K., and J.-L.C.

Data curation: J.N.P., H.L., J.V., C.-F.Y., J.-Y.D., C.Lo., C.C., Y.S., L.A., A.C.

Formal analysis: J.N.P., J.V., E.F., J.E.H., A.B., C.C., Y.S., A.C.

Funding acquisition: S.B.-D., and J.-L.C.

Investigation: J.N.P., H.L., J.V., E.F., C.-F.Y., J.E.H., M.O., R.Y., A.B., C.C., Y.S., A.C., S.B.-D.

Methodology: J.N.P., H.L., J.V., R.Y., E.F., J.E.H.,

Project administration: J.N.P., S.B.-D., and J.-L.C.

Resources: C.L., C.S., J.-Y.D., C.L., A.G., P.B., T.L.V., J.R., A.B., C.C., Y.S., A.Y., D.L., M.R., M.A., D.W.F., A.A.A., C.D., J.F., *Etablissement du Sang study group*, A.B., M.T.G., L.F.B., K.R., D.P., S.G., J.H., H.H., M.S., H.S., A.A., H.E.O., I.A.G., H.S., F.M.-T., A.G.-C., A.S., *GEN-COVID Study Group*, L.I.G.G., F.M.-T., A.G.-C., A.S., I.R., A.E.F., A.K., Y.C., S.E.B., R.L., Y.A., S.S.K., A.B., F.M., A.B., J.E.B., D.M., N.M., S.A.M., J.B., C.-L.K.

Supervision: J.N.P., S.B.-D., and J.-L.C.

Validation: J.N.P., S.B.-D., and J.-L.C. Visualization: J.N.P. and J.V.

Writing - original draft: J.N.P. and J.-L.C.

Writing - review & editing: J.N.P., J.V., R.Y., E.F., M.O., J.E.H., C.L., C.S., J.-Y.D., C.L., A.G., P.B., T.L.V., J.R., A.B., C.C., Y.S., A.Y., D.L., M.R., M.A., D.W.F., A.A.A., C.D., J.F., *Etablissement du Sang study group*, A.B., M.T.G., L.F.B., K.R., D.P., S.G., J.H., H.H., M.S., H.S., A.A., H.E.O., I.A.G., H.S., F.M.-T., A.G.-C., A.S., *GEN-COVID Study Group*, L.I.G.G., F.M.-T., A.G.-C., A.S., I.R., A.E.F., A.K., Y.C., S.E.B., R.L., Y.A., S.S.K., A.B., F.M., A.B., J.E.B., D.M., N.M., S.A.M., J.B., G.C.I., J.L., D.B., P.Z., L.A., A.C., A.P., N.L., S.B.-D., C.-L.K., J.-L.C.

## Competing interests

The authors declare that they have no competing interests.

## Members of the Etablissement du Sang study group

Brigitte Bonneaudeau^1^, Fabrice Cognasse^5,6^, Dorothée Cannet^2^, Pierre Gallian^3^, Michel Jeanne^4^, Pascal Morel^1^, Magali Perroquin^4^, Pascale Richard^1^, Pierre Tiberghien^1^, Hind Hamzeh-Cognasse^5,6^

^1^Etablissement Français du sang, La Plaine St-Denis, France.

^2^Etablissement Français du sang, Dijon, France.

^3^Etablissement Français du sang, Marseille, France.

^4^Etablissement Français du sang, Bordeaux, France.

^5^Etablissement Français du sang, Saint-Étienne, France.

^6^ SAINBIOSE, INSERM, U1059, University of Lyon, Université Jean-Monnet Saint-Étienne.

## Members of GEN-COVID Study Group (www.gencovid.es)

Antonio Aguilera Guirao¹; Julián Álvarez Escudero²; Antonio Antela López³; Gema Barbeito Castiñeiras¹; Xabier Bello Paderne⁴; Miriam Ben García⁴; María Victoria Carral García⁵; Miriam Cebey López⁴; Amparo Coira Nieto¹; Mónica Conde Pájaro⁶; José Javier Costa Alcalde¹; María José Currás Tuala⁴; Ana Isabel Dacosta Urbieta⁴; Blanca Díaz Esteban⁴; María Jesús Domínguez Santalla³; Cristina Fernández Pérez⁶; Juan Fernández Villaverde⁷; Cristóbal Galbán Rodríguez⁷; José Luis García Allut⁷; Luisa García Vicente⁴; Elena Giráldez Vázquez⁷; Alberto Gómez Carballa⁴; José Gómez Rial⁴; Francisco Javier González Barcala⁸; Beatriz Guerra Liñares⁶; Pilar Leboráns Iglesias⁴; Beatriz Lence Massa⁷; Marta Lendoiro Fuentes⁴; Montserrat López Franco⁴; Ana López Lago⁷; Federico Martinón-Torres⁴; Antonio Salas⁴⁹; Daniel Navarro De la Cruz¹; Eloína Núñez Masid¹⁰; Juan Bautista Ortolá Devesa¹¹; Jacobo Pardo Seco⁴; María Pazo Núñez³; Marisa Pérez del Molino Bernal¹; Hugo Pérez Freixo⁶; Lidia Piñeiro Rodríguez⁴; Sara Pischedda⁴; Manuel Portela Romero¹²; Antonio Pose Reino³; Gloria María Prada Hervella²; Teresa Queiro Verdes⁶; Lorenzo Redondo Collazo⁴; Patricia Regueiro Casuso⁴; Susana Rey García⁴; Sara Rey Vázquez⁴; Vanessa Riveiro Blanco⁸; Irene Rivero Calle⁴; Carmen Rivero Velasco⁷; Nuria Rodríguez Núñez⁸; Carmen Rodríguez-Tenreiro Sánchez⁴; Eva Saborido Paz⁷; José Miguel Sadiki Orayyou⁴; Carla Saito Villanueva⁷; Sonia Serén Fernández⁴; Pablo Souto Sanmartín⁶; Manuel Taboada Muñiz²; Rocío Trastoy Pena¹; Mercedes Treviño Castellano¹; Luis Valdés Cuadrado⁸; Pablo Varela García³; María Soledad Vilas Iglesias⁴; Sandra Viz Lasheras⁴; Rocio Ferreiro-Iglesias¹³; Iria Bastón-Rey¹³; Cristina Calviño-Suárez¹³.

¹ Microbiology Service, Hospital Clínico Universitario de Santiago, Santiago de Compostela, Galicia, Spain.

² Anesthesiology and Resuscitation Service, Hospital Clínico Universitario de Santiago, Santiago de Compostela, Galicia, Spain.

³ Internal Medicine Service, Hospital Clínico Universitario de Santiago, Santiago de Compostela, Galicia, Spain.

⁴ Translational Pediatrics and Infectious Diseases, Pediatrics Department, Hospital Clínico Universitario de Santiago, Santiago de Compostela, Spain, and GENVIP Research Group (www.genvip.org), Instituto de Investigación Sanitaria de Santiago, Universidad de Santiago de Compostela, Galicia, Spain.

⁵ Director of Nursing Processes, Hospital Clínico Universitario de Santiago, Santiago de Compostela, Galicia, Spain.

⁶ Preventive Medicine Unit, Hospital Clínico Universitario de Santiago, Santiago de Compostela, Galicia, Spain.

## Data and materials availability

scRNA-seq data will be deposited in NCBI BioProject, with accession numbers provided upon publication. All additional data supporting the findings of this study are available in the main text or supplementary materials. All publicly available software, packages, and code used in this study are described in the Methods section. No original/custom code was developed for this study. Under a Material/Data Transfer Agreement with the Rockefeller University or INSERM, all raw and processed data as well as biological materials will be made available by the corresponding authors upon request.

## Supplementary Materials for

The PDF file includes

Figs. S1 to S5 Tables S1 to S6

**Supplementary Figure 1.**
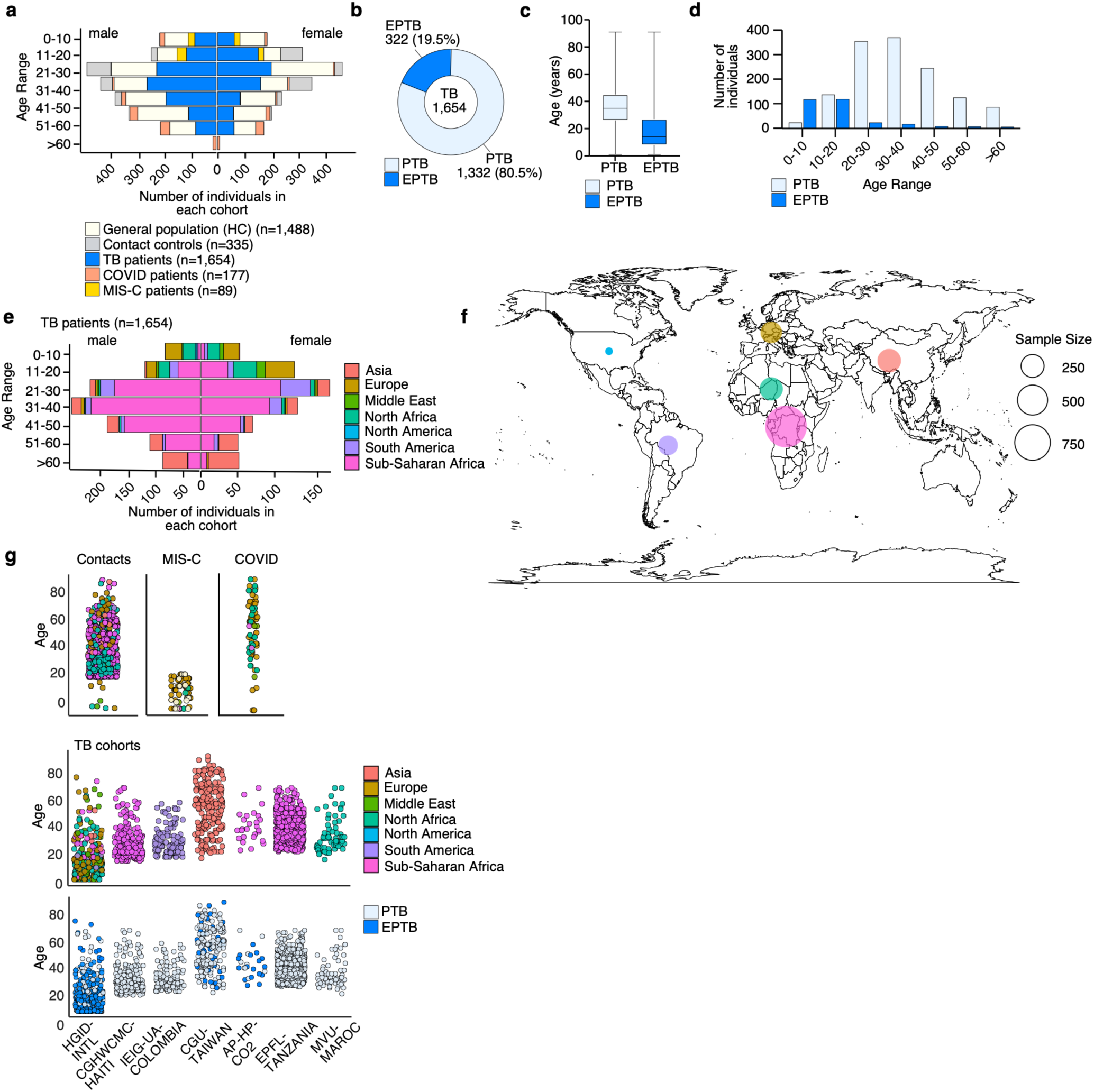
Demographic features of the TB cohort analyzed for neutralizing IFN-γ and IFN-γR2 autoantibodies. **(A)** Age and sex distribution of individuals in the general population (HC, white, n=1,488), contact controls (gray, n=335), COVID (orange; n= 177), MIS-C (yellow; n= 89), and TB cohort (blue; n = 1,654). **(B)** Distribution of pulmonary TB (PTB, light blue, n=1,332) and extrapulmonary TB (EPTB, dark blue, n=322) among the 1,654 TB patients. **(C)** Age distribution of PTB (light blue) and EPTB (dark blue) cases shown as box plots. **(D)** Age-stratified per decade of life histogram of PTB (light blue) and EPTB (dark blue) patients. **(E)** Ethnic, age, and sex distribution of TB patients. Individuals are colored by region of origin: Asia (pink), Europe (orange), Middle East (green), North Africa (light green), North America (blue), South America (purple), and Sub-Saharan Africa (magenta). **(F)** Global map of TB patient sampling as depicted in E. **(G)** Ethnic distribution of contact controls (n = 335, top left), MIS-C patients (n=89, top middle), severe COVID-19 pneumonia patients (n=177, top right), TB cohorts (n = 1,654, middle), and TB type by cohort (n = 1,654, bottom).

**Supplementary Table 1:** Demographic information of aggregate study groups.

|  | GEN POP | CONTROLS | TB | TB TYPE |  |
|  |  |  |  | PTB | EPTB |
|---|---|---|---|---|---|
| N | 1488 (1535) | 335 (692) | 1654 (1774) | 1349 (1428) | 305 (347) |
| AGE RANGE | 1-70 | 1-70 | 1-94 | 1-91 | 1-94 |
| MEDIAN AGE | 35 | 33 | 32 | 35 | 14 |
| FEMALE | 659 *(44.2%)* | 169 *(50.4%)* | 625 *(37.7%)* | 471 *(34.9%)* | 154 *(50.4%)* |
| MALE | 829 *(55.7%)* | 166 *(49.5%)* | 1029 *(62.2%)* | 878 *(65.1%)* | 151 *(49.5%)* |
| ETHNIC DISTRIBUTION |  | SUB-SAHARAN AFRICA: 299 *(89.2%)* | SUB-SAHARAN AFRICA: 939 *(56.7%)* | SUB-SAHARAN AFRICA: 906 *(67.1%)* | SUB-SAHARAN AFRICA: 33 *(10.8%)* |
|  |  | N. AFRICA: 5 *(1.5%)* | N. AFRICA: 176 *(10.6%)* | N. AFRICA': 91 *(6.7%)* | N. AFRICA: 85 *(27.8%)* |
|  | EUROPE: 276 *(18.5%)* | EUROPE: 4 *(1.2%)* | EUROPE: 130 *(7.8%)* | EUROPE: 37 *(2.7%)* | EUROPE: 93 *(30.4%)* |
|  | ASIA: 47 *(3.1%)* | ASIA: 26 *(7.7%)* | ASIA: 223 *(13.4%)* | ASIA: 171 *(12.3%)* | ASIA: 52 *(17.0%)* |
|  |  | MIDDLE EAST: 1 *(0.2%)* | MIDDLE EAST: 48 *(2.9%)* | MIDDLE EAST': 17 *(1.2%)* | MIDDLE EAST: 31 *(10.1%)* |
|  |  |  | S. AMERICA: 135 *(8.2%)* | S. AMERICA: 127 *(9.4%)* | S. AMERICA: 8 *(2.6%)* |
|  |  |  | N. AMERICA: 3 *(0.1%)* |  | N. AMERICA: 3 *(0.9%)* |
|  | GEN POPULATION: 1212 *(81.4%)* |  |  |  |  |

*N indicates the number of samples tested per group. Values in parentheses represent the total tested; values outside parentheses indicate those included in downstream analyses with complete sex, age, and ethnicity data.*

**Supplementary Table 2:** Demographic information of each TB cohort.

|  | CGU-TAIWAN | AP-HP-CO2 FRANCE | IEIG-UDEA-COLOMBIA | CGHWCMC-HAITI | EPFL-TANZANIA | HGID-INTL | MVUMAROC MOROCCO |
|---|---|---|---|---|---|---|---|
| N | 211 | 27 | 122 | 216 | 656 | 356 | 66 |
| AGE RANGE | 17-94 | 23-70 | 18-59 | 15-70 | 22-70 | 1-78 | 16-70 |
| MEDIAN AGE | 58 | 39 | 27 | 25 | 38 | 14 | 31 |
| FEMALE | 97<br>(*45.9%*) | 9<br>(*33.3%)* | 64<br>(*52.4%*) | 94<br>(*43.5%*) | 180<br>(*27.4%*) | 181<br>(*50.8%*) | 0<br>(*0%*) |
| MALE | 114<br>(*54.0%*) | 18 (*66.6%)* | 58<br>(*47.5%*) | 122<br>(*56.4%*) | 476<br>(*72.5%*) | 175<br>(*49.1%*) | 66<br>(*100%*) |
| TB TYPE | PTB: 170<br>(*80.5%*) | PTB: 10<br>(*37%*) | PTB: 122<br>(*100%*) | PTB: 216<br>(*100%*) | PTB: 656<br>(*100%*) | PTB: 92<br>(*25.8%*) | PTB: 66<br>(*100%*) |
|  | EPTB: 41<br>(*19.4%*) | EPTB: 17<br>(63*%*) |  |  |  | EPTB: 264<br>(*74.2%*) |  |
| ETHNIC DISTRIBUTION |  | SUB-SAHARAN AFRICA: 27 (*100%*) |  | SUB-SAHARAN AFRICA: 216 (*100%*) | SUB-SAHARAN AFRICA: 656 (*100%*) | SUB-SAHARAN AFRICA: 40 (*15.6%*) |  |
|  |  |  |  |  |  | N. AFRICA: 110 (*30.8%*) | N. AFRICA: 66 (*100%*) |
|  |  |  |  |  |  | EUROPE: 130 (*36.5%*) |  |
|  | ASIA: 211(*100%*) |  |  |  |  | ASIA: 12 (*3.3%*) |  |
|  |  |  |  |  |  | MIDDLE EAST: 48 (*13.4%*) |  |
|  |  |  | S. AMERICA: 122 (*100%*) |  |  | S. AMERICA: 13 (*3.6%*) |  |
|  |  |  |  |  |  | N. AMERICA: 3 (*0.8%*) |  |

**Supplementary Figure 2.**
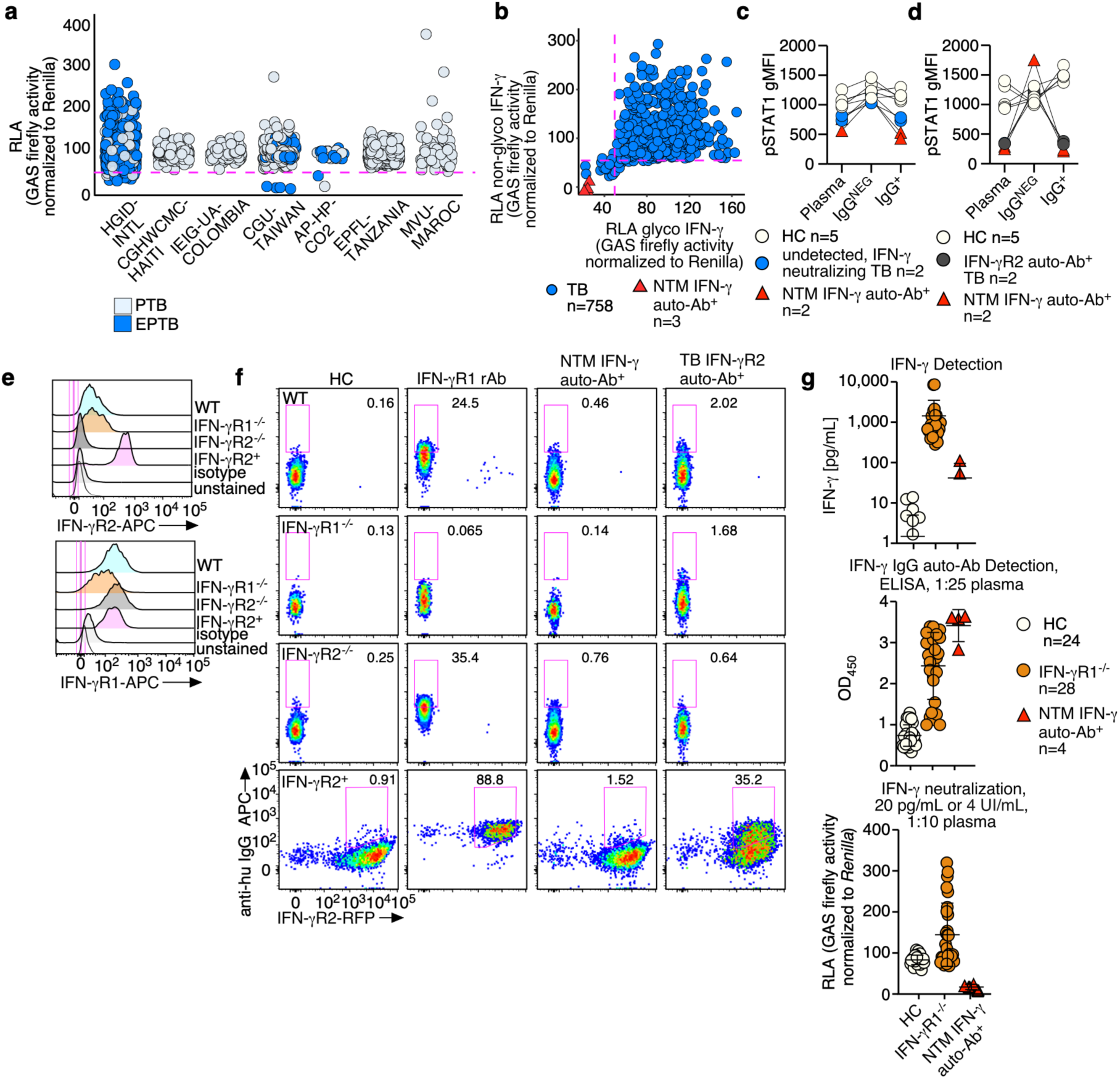
Validation and detection of IFN-γ or IFN-γR2 auto-Abs in TB patients. **(A)** Antigen-agnostic approach for the identification of auto-Abs neutralizing IFN-γ activity from the plasma of serum of TB patients. Gamma interferon activation site (GAS)-specific luciferase neutralization assay showing relative luciferase activity (RLA) following low-dose IFN-γ stimulation (20 pg/mL or 4 UI/mL) in the presence of plasma from PTB patients (light blue circles) or EPTB patients (dark blue circles) per cohort. The neutralization threshold (<53% RLA) is defined based on responses from the general population and contact controls. **(B)** Luciferase-based IFN-γ neutralization assay comparing glycosylated and non-glycosylated forms of IFN-γ in TB patients (blue circles) and EM patients with known IFN-γ auto-Abs (red triangles). Vertical line indicates 53% RLA threshold for neutralizing activity. **(C–D)** Flow cytometric quantification of pSTAT1 signaling in THP-1 cells stimulated with IFN-γ (20 pg/mL or 4UI/mL) in the presence of total plasma, IgG depleted fraction, or purified IgG from healthy controls (HC, white), patients with IFN-γ neutralization without detectable IFN-γ/ IFN-γR1/ IFN-γR2 IgG (B) (undetected IFN-γ neutralizing, blue), IFN-γR2 auto-Ab–positive TB patients (C)(dark grey), and EM IFN-γ auto-Ab patients (red). **(E)** Flow cytometry histograms showing surface expression of IFN-γR1 (bottom) or IFN-γR2 (top) on WT (cyan), IFN-γR1^−/−^ (orange), IFN-γR2^−/−^ (grey), or IFN-γR2-overexpressing (pink) THP-1 cell lines. **(F)** Representative flow cytometry plots of WT, IFN-γR1⁻/⁻, IFN-γR2⁻/⁻, and IFN-γR2-overexpressing THP-1 cells incubated with either a recombinant anti–IFN-γR1 monoclonal antibody or with plasma from a healthy control (HC), an NTM-infected patient with IFN-γ auto-Abs, or a TB patient with IFN-γR2 auto-Abs. Binding was detected using a secondary anti-human IgG antibody. (**G**) Circulating IFN-γ concentrations measured by ELISA (pg/mL) (top), IFN-γ–specific IgG autoantibody detection by ELISA (OD₄₅₀; plasma diluted 1:25) (middle), and functional IFN-γ neutralization measured by inhibition of GAS-driven firefly luciferase activity (RLA, normalized to Renilla) following stimulation with 20 pg/mL IFN-γ (or 4 IU/mL) in the presence of 1:10 diluted plasma (bottom). Healthy controls (HC, white circles, n = 24), IFN-γR1^-/-^ patients (orange, circles, n = 28), and NTM patients with neutralizing IFN-γ auto-Abs (red, triangles, n = 4). For large-scale screening, each sample was tested once (A), except for those falling below the neutralization threshold (<53% RLA), which were tested at least twice. Samples from the general population were also tested at least twice to establish the threshold. Data in panels B–G represent results from a minimum of two independent experiments.

**Supplementary Figure 3.**
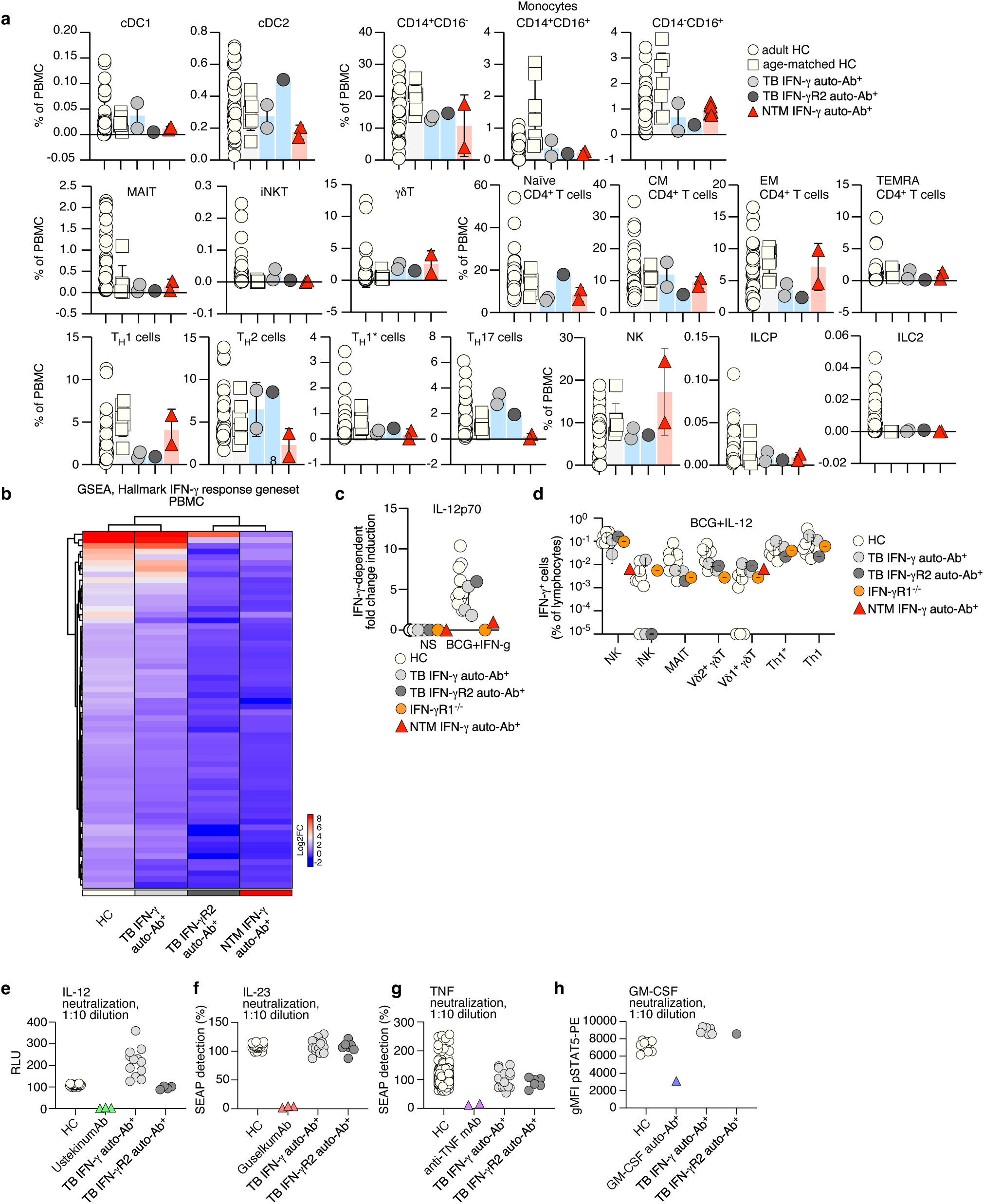
TB patients with IFN-γ or IFN-γR2 auto-Abs have intact antimycobacterial immunity. **(A)** Flow cytometric profiling of PBMCs showing the frequencies of lymphocyte and myeloid subsets of healthy controls (HC, white circles), TB patients with neutralizing IFN-γ auto-Abs (light grey circles), IFN-γR2 auto-Abs (dark gray circles), and NTM-infected patients with IFN-γ auto-Abs (red triangles). Cell types include dendritic cells (cDC1, cDC2), monocytes (CD14+CD16−, CD14+CD16+, CD14−CD16+), mucosal-associated invariant T (MAIT) cells, invariant NKT (iNKT) cells, γδ T cells, CD4+ T cell memory subsets (naive, central memory [CM], effector memory [EM], and terminally differentiated effector memory [TEMRA]), T helper subsets (Th1, Th2, Th17), innate lymphoid cells (ILC), and NK cells. **(B)** PBMCs from a healthy control (HC) were stimulated with 10 UI of IFN-γ in the presence of plasma or serum from: (i) a healthy control, (ii) a TB patient with IFN-γ auto-Abs, (iii) a TB patient with IFN-γR2 auto-Abs, or (iv) NTM-infected patients with IFN-γ auto-Abs. Shown is a heatmap of the Hallmark IFN-γ response gene set expression in total PBMC across these conditions. **(C)** Quantification of IL-12p70 (pg/mL) secretion by HC (n=7), TB patients with IFN-γ (n=1) or IFN-γR2 (n=1) auto-Abs, an NTM-infected with IFN-γ auto-Abs patient (n=1) and an IFN-γR1 deficient patient (n=1) PBMC following stimulation with BCG and IFN-γ. **(D)** Frequency of IFN-γ^+^ cells within innate and adaptive lymphocyte subsets following BCG + IL-12 stimulation across all groups. Percent of IFN-γ^+^ cells shown for each subset. **(E–H)** Functional luciferase-based assays measuring IL-12 (E), IL-23 (F), TNF (G), and GM-CSF (H) signaling activity in the presence of 1:10 diluted plasma from healthy controls (white), TB patients (blue circles), and monoclonal blocking antibodies (green triangle, ustekinumab for IL-12; orange triangle, guselkumab for IL-23; light purple triangle, TB patients treated with anti-TNF therapy; dark purple triangle, patients with auto-Abs to GM-CSF (*95*)). TB plasma does not impair IL-12 or IL-23 signaling, confirming specificity of auto-Ab-mediated neutralization for IFN-γ. For large-scale screening, each sample was tested once (B-C), those samples below the neutralization threshold (<53% RLA) were tested minimally twice.

**Supplementary Figure 4.**
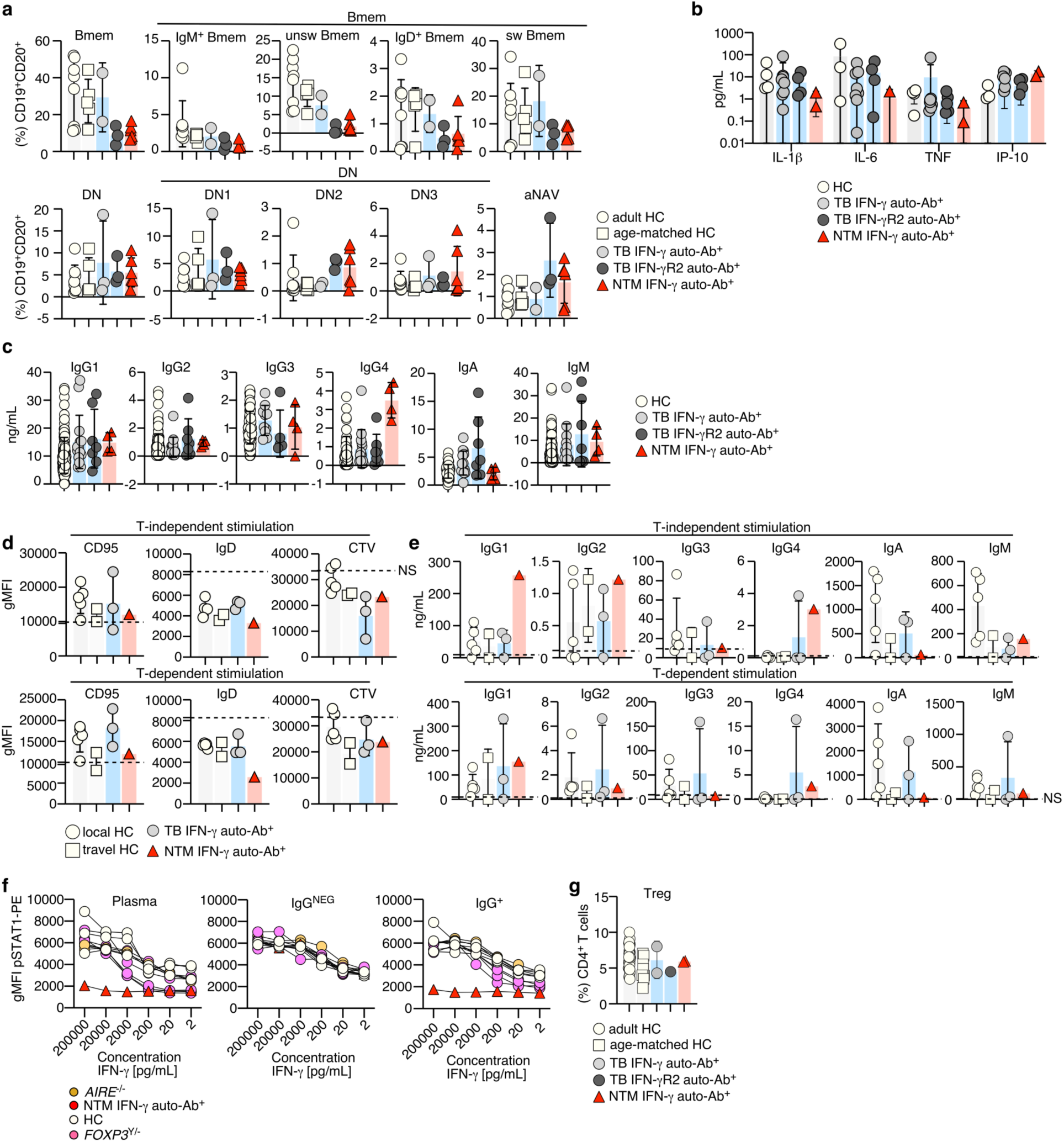
Distribution of B cell subsets and profiles of cytokines and antibodies repertoire in patients with IFN-γ or IFN-γR2 auto-Abs. (A) Total B cell frequencies and B cell subsets assessed by flow cytometry. Represented data are frequencies of live, single, CD19^+^CD20^+^ cells. (B) Plasma cytokine levels for IL-1β, IL-6, TNF, and IP-10 (pg/mL) healthy controls (HC), TB patients with IFN-γ or IFN-γR2 auto-Abs, and NTM-infected patients. (C) Total serum levels of IgG subclasses (IgG1–4), IgA, and IgM. Symbols represent individual donors: local healthy controls (open circles), TB patients with IFN-γ auto-Abs (grey circles), and NTM patients with IFN-γ auto-Abs (red triangles). (D) Expression of activation and proliferation markers in B cells following stimulation. Geometric mean fluorescence intensity (gMFI) of CD95 and IgD, and CellTrace Violet (CTV) dilution as a measure of proliferation, are shown under T-independent (top) and T-dependent (bottom) conditions. Symbols represent individual donors: local healthy controls (open circles), travel healthy controls (open squares), TB patients with IFN-γ auto-Abs (grey circles), and NTM patients with IFN-γ auto-Abs (red triangles). (E) Immunoglobulin secretion measured in culture supernatants under the same conditions. Concentrations of IgG subclasses (IgG1–IgG4), IgA, and IgM are shown. Symbols represent individual donors: local healthy controls (open circles), travel healthy controls (open squares), TB patients with IFN-γ auto-Abs (grey circles), and NTM patients with IFN-γ auto-Abs (red triangles). (F) Phospho-STAT1 (pSTAT1) geometric mean fluorescence intensity (gMFI) in IFN-γ–stimulated cells across a titration of recombinant IFN-γ (pg/mL), measured in the presence of whole plasma (left), IgG-depleted plasma (IgG^NEG^; middle), or purified IgG (IgG^+^; right). Symbols represent individual donors: *AIRE*^-/-^ (yellow circles), NTM-infected patients with IFN-γ auto-Ab^+^ (red triangles), healthy controls (HC; white circles), and *FOXP3*^Y/-^ (pink circles). (G) Frequency of CD4^+^ regulatory T cells (Treg; % of CD4^+^ T cells) across groups. Adult healthy controls (white circles), age-matched healthy controls (white squares), TB IFN-γ auto-Ab^+^ (light grey circles), TB IFN-γR2 auto-Ab^+^ (dark grey circles), and NTM-infected patients with IFN-γ auto-Ab^+^ (red triangles) are shown.

**Supplementary Table 3:** Overlap between significantly enriched autoreactivities in TB patients harboring IFN-γR2 auto-Abs and genes upregulated in heat-killed Mtb–stimulated PBMCs.

See attached Supplementary Table 3.xlsx

**Supplementary Table 4:** Connectome analysis of significant autoreactivities in TB patients with IFN-γR2 auto-Abs targeting heat-killed Mtb–induced genes.

See attached Supplementary Table 4.xlsx

**Supplementary Figure 5.**
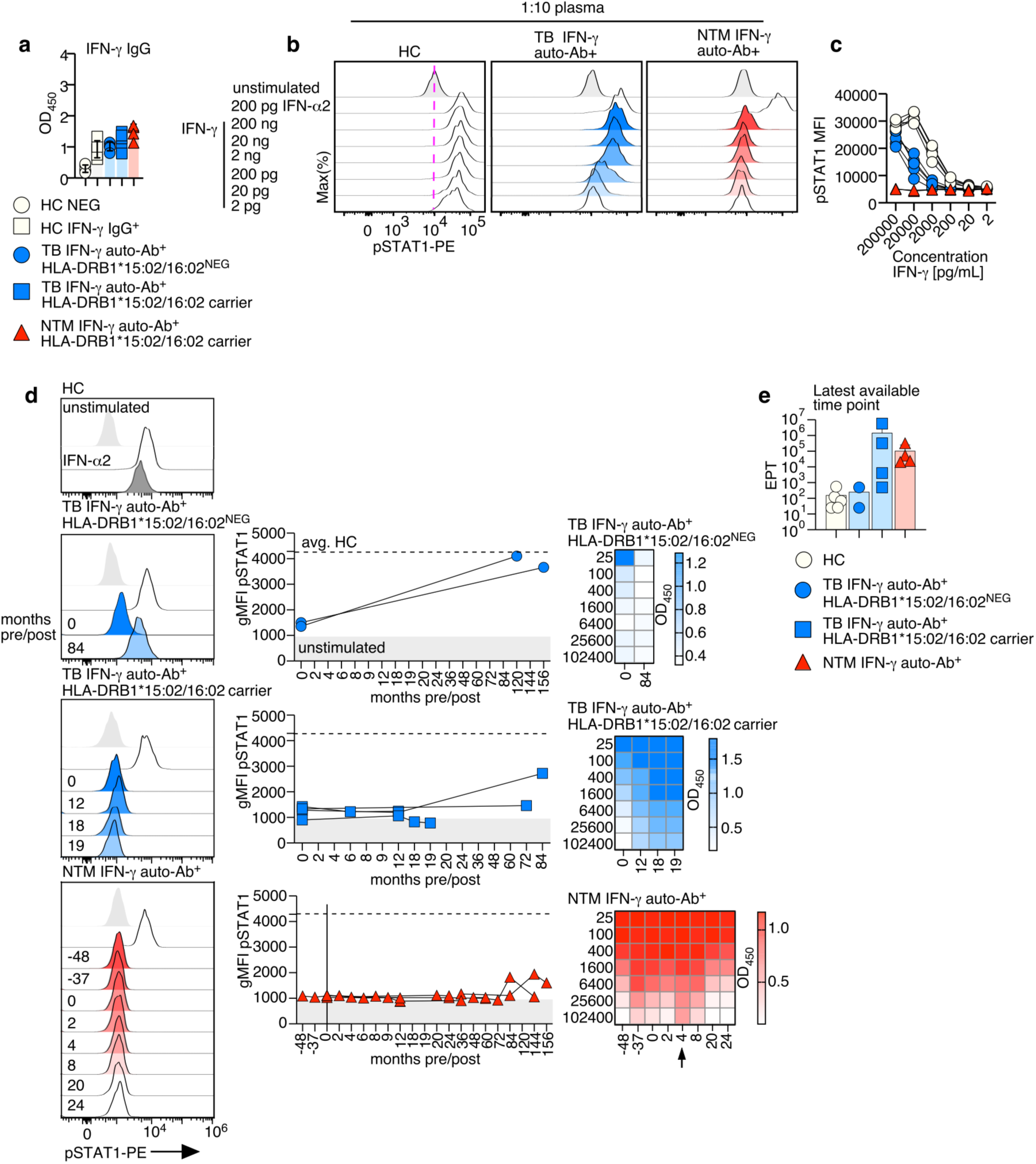
Functional characterization and longitudinal sampling of HLA-restricted IFN-γ auto-Abs in TB and NTM-infected patients. (A) Levels of IFN-γ-specific IgG in healthy controls without (HC^NEG^, white circles, n=5) or with IFN-γ-specific IgG (HC IFN-γ IgG^+^, white squares, n=5); IFN-γR1-deficient patients (IFN-γR1^-/-^, orange circles, n=5); TB patients with IFN-γ auto-Abs lacking (blue circles, n=4) or carrying (blue squares, n=5) HLA-DRB1*15:02/16:02 alleles; and NTM-infected patients with IFN-γ auto-Abs and HLA-DRB1*\**15:02/16:02 alleles(red triangles, n=5). (B) Representative histograms showing pSTAT1 induction in THP-1 cells stimulated with increasing concentrations of IFN-γ (2 pg to 200 ng/mL) or 200 pg/mL IFN-α2 in the presence of 1:10 diluted plasma from healthy controls (top), TB patients with IFN-γ auto-Abs (middle), or NTM-infected patients with IFN-γ auto-Abs (bottom). Vertical magenta dashed line indicates baseline pSTAT1 levels in unstimulated cells. (C) Quantification of pSTAT1 mean fluorescence intensity (MFI) in THP-1 cells from each group across IFN-γ concentrations. (D) Representative histograms of STAT1 phosphorylation (pSTAT1-PE) following IFN-γ stimulation over time in a healthy control (HC), TB IFN-γ auto-Ab^+^ patients (HLA-DRB1*15:02/16:02 non-carrier and carrier), and an NTM IFN-γ auto-Ab^+^ patient. Timepoints are shown relative to clinical sampling (months pre/post). Corresponding quantification of pSTAT1 geometric mean fluorescence intensity (gMFI) is shown (middle panels), with the dashed line indicating the average HC response. Heatmaps depict IFN-γ–specific IgG auto-Ab titers measured by ELISA (OD₄₅₀) across serial plasma dilutions over time for each patient group. The arrow indicates the time of clinical intervention where applicable. (E) Endpoint titers (EPT) among groups at the most recent follow-up. Symbols represent individual subjects: healthy controls (HC, white circles), TB IFN-γ auto-Ab^+^ HLA-DRB1*15:02/16:02 non-carriers (blue circles), TB IFN-γ auto-Ab^+^ HLA-DRB1*15:02/16:02 carriers (blue squares), and NTM IFN-γ auto-Ab^+^ patients (red triangles).

**Supplementary Table 5:** Deep Immunophenotyping.

| Target | Fluorochrome | Clone | Vendor | Catalog Number | Dilution |
|---|---|---|---|---|---|
| γδTCR | BUV661 | 11F2 | BD Biosciences | 750019 | 1:50 |
| CXCR3 | BV750 | 1C6 | BD Biosciences | 746895 | 1:20 |
| CCR4 | BUV615 | 1G1 | BD Biosciences | 613000 | 1:20 |
| CD141 | BB515 | 1A4 | BD Biosciences | 565084 | 1:40 |
| CD57 | FITC | HNK-1 | BD Biosciences | 347393 | 1:80 |
| Vδ2 TCR | PerCP | B6 | BioLegend | 331410 | 1:160 |
| Vα7.2 TCR | PerCP-Cy5.5 | 3C10 | BioLegend | 351710 | 1:40 |
| Vδ1 TCR | PerCP-Vio700 | REA173 | Miltenyi Biotec | 130-120-441 | 1:100 |
| CD14 | Spark Blue 550 | 63D3 | BioLegend | 367148 | 1:40 |
| CD1c | Alexa Fluor 647 | L161 | BioLegend | 331510 | 1:50 |
| CD38 | APC-Fire 810 | HB-7 | BioLegend | 356644 | 1:30 |
| CD27 | APC H7 | M-T271 | BD Biosciences | 560222 | 1:50 |
| CD127 | APC-R700 | HIL-7R-M21 | BD Biosciences | 565185 | 1:50 |
| CD19 | Spark NIR 685 | HIB19 | BioLegend | 302270 | 1:80 |
| CD45RA | BUV395 | 5H9 | BD Biosciences | 740315 | 1:80 |
| CD16 | BUV496 | 3G8 | BD Biosciences | 612944 | 1:160 |
| CD11b | BUV563 | ICRF44 | BD Biosciences | 741357 | 1:100 |
| CD56 | BUV737 | NCAM16.2 | BD Biosciences | 612767 | 1:80 |
| CD4 | cFluor 568 | SK3 | Cytek | R7-20042 | 1:80 |
| CD8 | BUV805 | SK1 | BD Biosciences | 612889 | 1:80 |
| MR1 tetramer | BV421 |  | NIH Tetramer Core |  | 1:100 |
| CD11c | BV480 | B-ly6 | BD Biosciences | 566135 | 1:40 |
| CD45 | BV510 | HI30 | BD Biosciences | 563204 | 1:80 |
| CD33 | BV570 | WM53 | BioLegend | 303417 | 1:80 |
| iNKT | BV605 | 6B11 | BD Biosciences | 743999 | 1:25 |
| CD161 | BV650 | DX12 | BD Biosciences | 563864 | 1:25 |
| CCR6 | BV711 | G034E3 | BioLegend | 353436 | 1:80 |
| CCR7 | BV785 | G043H7 | BioLegend | 353230 | 1:40 |
| CD3 | Pacific Blue | SK7 | BioLegend | 344824 | 1:80 |
| CD20 | Pacific Orange | HI47 | Invitrogen | MHCD2030 | 1:50 |
| CD123 | Super Bright 436 | 6H6 | Invitrogen | 62-1239-42 | 1:40 |
| Vβ11 TCR | PE | REA559 | Miltenyi Biotec | 130-123-561 | 1:160 |
| CD24 | PE-AF 610 | SN3 | Invitrogen | MHCD2422 | 1:25 |
| CD25 | PE-AF 700 | 3G10 | Invitrogen | MHCD2524 | 1:25 |
| CRTH2 | biotin | BM16 | Invitrogen | 13-2949-82 | 1:50 |
| CD209 | PE-Cy7 | 9E9A8 | BioLegend | 330114 | 1:25 |
| CD117 | PE-Dazzle 594 | 104D2 | BioLegend | 313226 | 1:80 |
| HLA-DR | PE-Fire 810 | L243 | BioLegend | 307683 | 1:50 |
| CD66b | APC | G10F5 | eBioscience | 1305118 | 1:50 |
| Streptavidin | PE-Cy5 |  | BioLegend | 405205 | 1:3000 |

**Supplementary Table 6:** B cell immunophenotyping.

| Target | Fluorochrome | Clone | Vendor | Catalog Number | Dilution |
|---|---|---|---|---|---|
| CD10 | BUV737 | HI10a | BD Biosciences | 741825 | 1:100 |
| CD23 | BUV805 | EBVCS-5 | BD Biosciences | 749448 | 1:250 |
| CD80 | FITC | 2D10 | BioLegend | 305206 | 1:50 |
| FcRL4 | PerCP-Cy5.5 | 413D12 | BioLegend | 340211 | 1:50 |
| CD138 | PE-Dazzle 594 | MI15 | BioLegend | 356529 | 1:250 |
| FcRL5 | APC | 509f6 | BioLegend | 340305 | 1:50 |
| CD269 | APC/Fire750 | 19F2 | BioLegend | 357515 | 1:250 |
| CXCR3 | BUV496 | 1C6/CXCR3 | BD Biosciences | 741178 | 1:50 |
| CD20 | Alexa Fluor 532 | 2H7 | Thermo Fisher | 58-0209-42 | 1:50 |
| CD11b | BUV395 | ICRF44 | BD Biosciences | 563839 | 1:50 |
| CD38 | BUV661 | HIT2 | BD Biosciences | 612970 | 1:50 |
| CD24 | BUV563 | ML5 | BD Biosciences | 741364 | 1:50 |
| CD56 | V450 | B159 | BD Biosciences | 560360 | 1:250 |
| CD3 | V450 | UCHT1 | BD Biosciences | 560365 | 1:450 |
| CD5 | BV480 | UCHT2 | BD Biosciences | 566122 | 1:50 |
| IgM | BV570 | MHM-88 | BioLegend | 314517 | 1:50 |
| CD95 | BV605 | DX2 | BioLegend | 305627 | 1:50 |
| HLA-DR | Qdot605 | TU36 | Thermo Fisher | Q10052 | 1:250 |
| CD40 | BV650 | 5C3 | BioLegend | 334337 | 1:50 |
| IgD | BV785 | IA6-2 | BioLegend | 348242 | 1:250 |
| CD21 | PE | B-ly4 | BD Biosciences | 555422 | 1:250 |
| CD86 | Alexa 647 | IT2.2 | BioLegend | 305415 | 1:250 |
| CD11c | Alexa 700 | Bu15 | BioLegend | 337219 | 1:1250 |
| CD27 | BV711 | O323 | BioLegend | 302833 | 1:100 |
| CXCR4 | BV421 | 12G5 | BioLegend | 306518 | 1:200 |
| CD19 | Spark/NIR685 | HIB19 | BioLegend | 302269 | 1:200 |
| IgA | Viogreen | IS11-8E10 | Miltenyi Biotec | 130-114-007 | 1:200 |
| CD71 | BV750 | M-A712 | BD Biosciences | 747308 | 1:200 |
| T-bet | PE/Cy7 | 4B10 | BioLegend | 644824 | 1:1350 |

## Notes

### Competing Interest Statement

The authors have declared no competing interest.

